# Massive origin activation and increased CDK2 expression accompany rapid DNA replication in activated T lymphocytes

**DOI:** 10.64898/2026.12.27.776979

**Authors:** Avraham Greenberg, María Arroyo López, Joyce Kamar, Leonor Daniel-Cohen, M. Cristina Cardoso, Michael Berger Itamar Simon

**Affiliations:** The Hebrew University of Jerusalem; Technische Universität Darmstadt

## Abstract

DNA replication combines efficiency with accuracy in order to faithfully replicate the whole genome fast enough. Although this generally takes 8-10 hours in mammalian cells, the extremely short S phases of activated CD8⁺ T cells offer us an opportunity to observe DNA replication in the extreme. Detailed analysis of local replication dynamics showed that at the level of individual replicons replication speed was not faster than that which we observe in slower cells. Noting that overall replication output was nonetheless increased, we turned to measurements of the global replication dynamics. This showed us two complementary strategies to accommodate the increased number of active replication forks: 1) replication forks are organised into larger domains than we see in slower cells; 2) there was increased parallelisation of the middle and late replication domains. Lastly, in an attempt to understand how cells are able to activate many origins at the same time we conducted proteomic analysis. Interestingly, there was no massive increase in replication factors, suggesting that the regular levels of most proteins in the replication pathway are not limiting to the replication capacity of the cell. Instead, we found that a specific group of proteins, notably CDK2, MRN complex, and topoisomerases were upregulated. This suggests the exciting possibility that a specific module of proteins could be sufficient to accelerate S phase.

## Introduction

The eukaryotic cell cycle is a highly regulated process that ensures cells divide efficiently while preserving genome integrity. One of the key vulnerabilities for the genetic fidelity of a cell is S phase, during which the entire genome is duplicated, requiring precise coordination of replication while minimising the risk of mutations and genomic instability (Alberts, 2022). 70 years ago it was discovered that DNA replication follows a non-random genomic order (Taylor, 1958), and subsequent work established that this programme is organised in both time and space (Chagin et al., 2010; Rhind & Gilbert, 2013; Vouzas & Gilbert, 2021). Replication timing (RT) maps generated initially by microarray (Farkash-Amar & Simon, 2010; MacAlpine et al., 2004; Schübeler et al., 2002) and more recently by sequencing (Blumenfeld et al., 2017; Marchal et al., 2018; Yehuda et al., 2017) have shown that each genomic region replicates at a characteristic point during S phase. This temporal programme is associated with cellular identity and can change during development and differentiation (Donley & Thayer, 2013; Hiratani & Gilbert, 2009; Rhind & Gilbert, 2013; Siefert et al., 2017).

Spatially, DNA synthesis progresses through a series of characteristic nuclear replication-foci patterns. Early S phase is characterised by numerous small foci distributed throughout the nuclear interior, followed by perinuclear and perinucleolar replication during mid S phase, and finally by large heterochromatic foci during late S phase (Berezney et al., 2000; Chagin et al., 2016; Leonhardt et al., 2000; O’Keefe et al., 1992). Additional subdivisions and atypical patterns have since been described (Brown et al., 2013; Pradhan et al., 2024; Rausch et al., 2020). Together, these observations established that DNA replication follows a highly ordered spatiotemporal programme.

S-phase duration varies dramatically across cell types and contexts (Bialic et al., 2022; Greenberg & Simon, 2022; Turrero García et al., 2016). At first glance, variation in S-phase duration might be expected to depend simply on the kinetics of individual replicons – the regions of DNA replicated from individual origins. The time required to duplicate a single replicon is determined by two parameters: the replication fork rate (FR) and the inter-origin distance (IOD), which defines the amount of DNA replicated by each pair of forks (Anglana et al., 2003; Conti et al., 2007). Consequently, FR and IOD are often used as proxy measures of S-phase progression (Pennycook et al., 2020). However, this perspective considers replicons in isolation, like in bacteria, whereas eukaryotic S phase requires the coordinated replication of thousands of replicons operating simultaneously across the genome. In our recent review (Greenberg & Simon, 2022) we showed the increasing evidence indicating that this coordination represents an additional layer of regulation at the mesoscale. Rather than being distributed randomly, replicons are organised into replication domains comprising multiple neighbouring replicons that are activated together (Berezney et al., 2000). In RT profiles these domains can be seen as constant timing regions (CTRs) represented by plateaus of similar replication timing separated by sharp transitional timing regions (TTRs)(Farkash-Amar & Simon, 2010; Rhind & Gilbert, 2013).

An additional view of this hierarchical organisation is provided by super-resolution microscopy. Classical replication foci can be resolved into multiple clustered nano-foci, which represent individual bidirectional replicons (Chagin et al., 2016). This makes it possible to take the macrolevel replication focus, which spans around 1 Mbp (Ma et al., 1998), and to ask about the individual replicons which make it up, connecting between different levels of resolution.

An extreme physiological example of rapid proliferation occurs during the clonal expansion of activated CD8⁺ T cells following antigen recognition. It is crucial that lymphocytes expand rapidly in order to turn the few T cells that recognise the antigen into a large population capable of defending against the pathogen (Marshall et al., 1969). These cells complete S phase in less than half of the textbook 8–10 hours observed in most mammalian cells (Greenberg & Simon, 2022; Lewis et al., 2026; Sugitani et al., 2022; Yoon et al., 2010). It is possible to simulate this activation in vitro by the addition of anti-CD3 and anti-CD28 antibodies to a macerated spleen(Wang et al., 2011), providing a unique opportunity to conveniently study genome duplication under conditions of exceptionally fast replication. How this acceleration is achieved remains unknown. Here, we show that rapid S phase is driven primarily at the mesoscale level, rather than at the local replicon level. It is characterised by enlarged replication domains and increased replication parallelisation. Crucially, quantitative mass spectrometry suggests that this heightened origin firing capacity is not caused by a general increase in replication machinery, including PCNA, DNA polymerases, RPA and other core replication factors. Instead, a more selective set of protein complexes was increased, including CDK2, Cyclin A2, multiple topoisomerases and the components of the MRN complex.

## Results

### Rapid S-Phase Progression in Activated CD8⁺ T Cells

To investigate the replication dynamics of rapidly proliferating lymphocytes, we isolated lymphocytes from mouse spleens and activated them in vitro using anti-CD3 and anti-CD28 antibodies (**Figure 1A**). During the first ∼24 h after activation, T cells undergo extensive growth and metabolic reprogramming as they transition from quiescence to rapid proliferation (Wang et al., 2011). We analysed cell division kinetics using CellTrace proliferation staining at different time points and found that our activated CD8⁺ T cells double with an average cell-cycle time of approximately 7.3 hours during the height of their expansion, around 2 days post-activation (**Figure 1B**). S-phase analysis using biparametric EdU/DAPI staining and flow cytometry demonstrated that 46.2% of cells were observed to be in S phase. This allows us to calculate a population-based estimate of S phase duration as approximately 3.4 hours (Figure 1C), consistent with prior studies (Lewis et al., 2026; Sugitani et al., 2022; Yoon et al., 2010). Cross-referencing these measurements against a meta-analysis of over 150 organisms and tissue types (Greenberg & Simon, 2022) places activated CD8⁺ T cells among the fastest-replicating mammalian cell populations documented to date (**Figure 1D**). By comparison, mouse embryonic fibroblasts (MEFs) exhibit an S-phase duration of approximately 9 hours (Bialic et al., 2022), while the murine T-lymphocyte cell line EL4 completes S phase in approximately 6 hours (Shinomiya et al., 1993). A potential mechanism to shorten S phase would be incomplete genome duplication across successive cell divisions, thereby reducing the total mass of DNA to be replicated. To rule out the possibility that activated CD8⁺ T cells duplicate only a fraction of their genome, we therefore measured total DNA content per cell at activation and at 93 hours post-activation. Cellular DNA content does not decrease throughout clonal expansion (**Figure 1E**). Indeed, the minor increase observed at later time points reflects the shift from a purely quiescent G1 population to an actively cycling pool containing cells in S and G2/M phases. Thus, activated CD8⁺ T cells rapidly duplicate their diploid genome with no detectable loss in DNA content.

**Figure 1.**
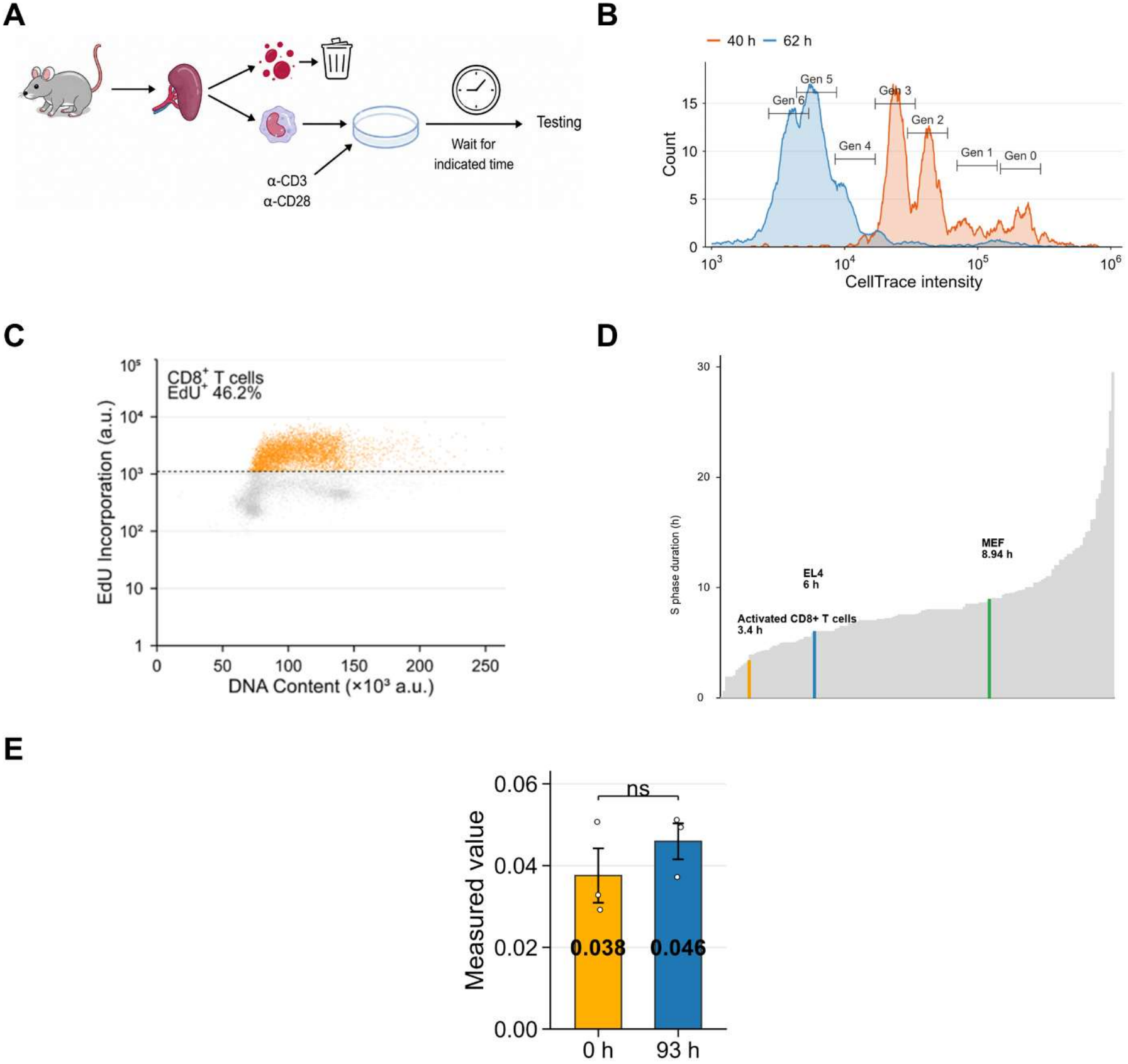
Rapid S phase in activated CD8⁺ T cells. (A) Experimental workflow. Briefly, spleens were removed from mice, red blood cells were lysed, lymphocytes were activated with anti-CD3 and anti-CD28, and cells were grown for the indicated times before analysis. (B) CellTrace histograms show counts for CD8⁺ T cells at 40 h and 62 h; generation labels show the FCS Express assignments. (C) Ten-minute EdU/DNA flow-cytometry display. Of 11,363 plotted parent events, 5,247 were EdU-positive (46.2%). DNA content (DAPI-A) is linear and EdU incorporation (Alexa Fluor 647-A) is shown on a log10 scale. Orange denotes threshold-positive events and grey denotes the remaining plotted parent. (D) Reference eukaryotic S-phase durations; activated CD8⁺ T cells (3.4 h), EL4 (6 h) and MEF (8.94 h) are highlighted. (E) DNA-content summary after activation. Points show independent observations; bars and printed values show arithmetic mean, and error bars show SEM (n = 3 per time point). Two-sided Welch t-test, P = 0.361 (ns).

### Replicon Completion Time is Not Accelerated in Activated CD8⁺ T Cells

We initially hypothesised that the accelerated S phase in activated CD8⁺ T cells might be driven by faster local replication kinetics, as seen in early Xenopus and Drosophila embryos, which dramatically condense S phase by activating origins at extremely close intervals (shortened inter-origin distances)(Blow et al., 2001; Farrell & O’Farrell, 2014; Hyrien & Méchali, 1993). There are also examples of S phase being shortened by increased fork rate (FR)(Gitlin et al., 2015; Hwang et al., 2017; Pennycook et al., 2020). To determine whether similar local adaptations operate in activated CD8⁺ T cells, we measured the replication FR and inter-origin distance (IOD) at the single-molecule level using DNA combing (Kaykov et al., 2016). MEF cells had a median fork rate of 1.83 kb/min, similar to that observed in other mammalian cells (Zhang et al., 2016). Both activated CD8⁺ T cells and EL4 cells showed significantly slower fork rates, with median fork rates of 0.73 and 0.52 kb/min, respectively (**Figure 2A**). The median inter-origin distance was comparable between activated CD8⁺ T cells and MEFs (100.78 and 101.26 kb, respectively) and similar to previous reports (Zhang et al., 2016), but was notably shorter in EL4 cells (52.88 kb) (**Figure 2B**), possibly due to shorter fibres. These measurements align closely with a previous report by Bakkenist and colleagues, which demonstrated that activated T cells maintain fork rates similar to primary fibroblasts while exhibiting slightly expanded origin spacing (Sugitani et al., 2022). Because two replication forks progress bidirectionally from each origin, the average time required to complete an individual replicon unit can be defined by the relationship:

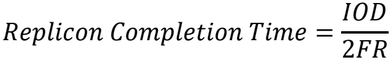

**Figure 2.**
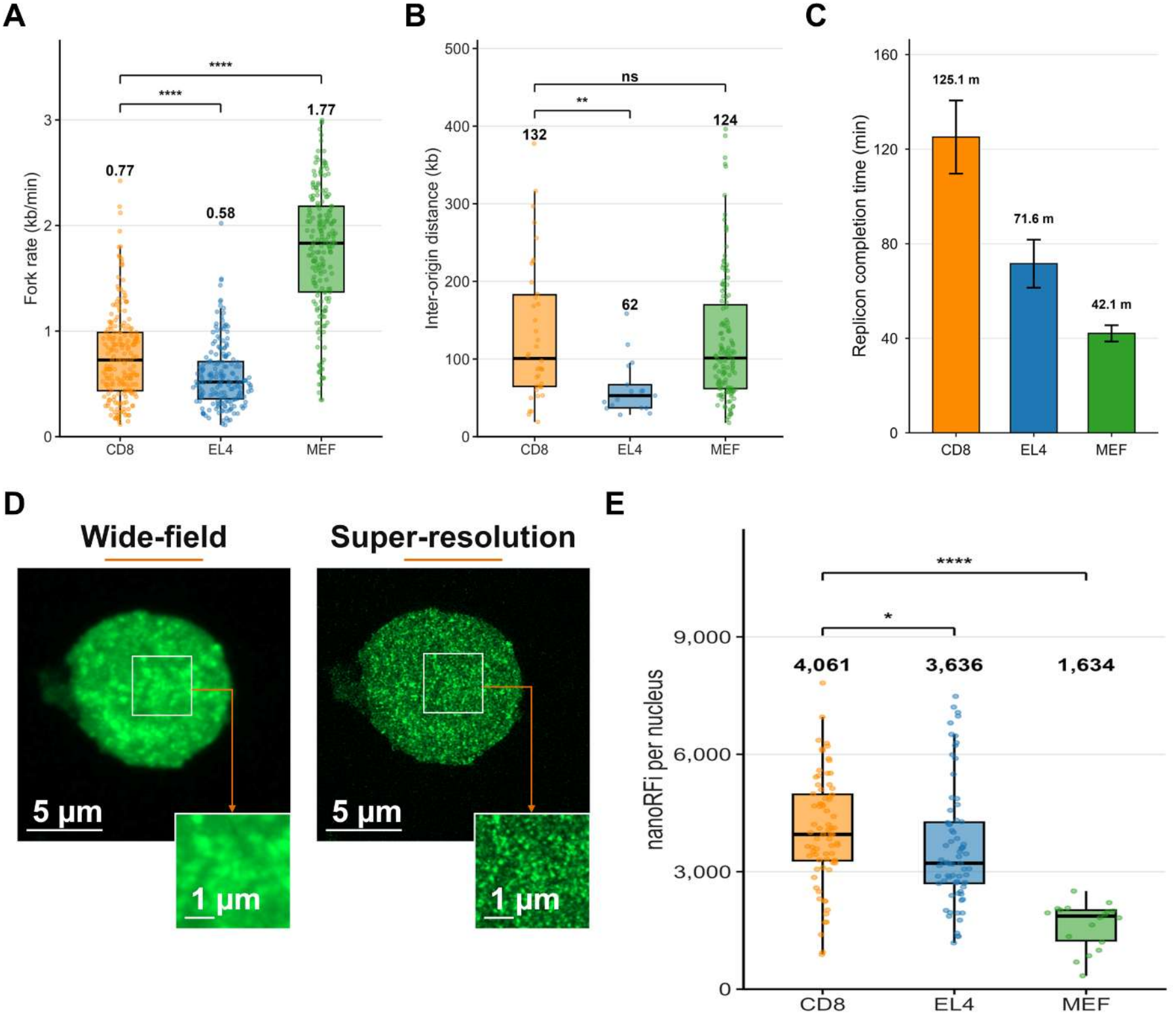
Rapid S phase progression reflects increased global replication output rather than faster local fork progression. (A) Replication fork rate measured by DNA fibre analysis in activated CD8⁺ T cells, EL4 and MEF. Boxplots show median, interquartile range and 1.5 x interquartile-range whiskers; every fibre is shown, and the printed values are arithmetic means. Wilcoxon rank-sum tests: CD8+ vs EL4, P = 7.13 x 10^-6; CD8+vs MEF, P = 2.03 x 10^-43. (B) Inter-origin distance measured by DNA fibre analysis in the same cell types. Display as in (A); printed values are arithmetic means. Wilcoxon rank-sum tests: CD8+vs EL4, P = 0.00148; CD8+vs MEF, P = 0.728. Median measured DNA-fibre lengths were 186.6 um for activated CD8⁺ T cells (n = 157 fibres), 60.8 um for EL4 (n = 159 fibres), and 288.9 um for MEF (n = 95 fibres). (C) Replicon completion time estimated as mean inter-origin distance divided by twice the mean fork rate. Estimated completion times were 125.1 min for CD8⁺ T cells, 71.6 min for EL4 and 42.1 min for MEF; no inferential test was applied. (D) Matched wide-field and super-resolution EdU images of the same nucleus. Boxed regions are shown at higher magnification below; scale bars, 5 um and 1 um. (E) Super-resolution nano-foci per nucleus. Labeled values are arithmetic means: 4,061, 3,636 and 1,634 for CD8+, EL4 and MEF, respectively (n = 75, 72 and 18). One-sided equal-variance Student’s t tests (alternative CD8+> comparator): CD8+ vs EL4, P = 0.0423; CD8+ vs MEF, P = 9.96 x 10^-11. Significance key: ns, P >= 0.05; *, P < 0.05; **, P < 0.01; ***, P < 0.001; ****, P < 0.0001.

Using this calculation, we estimated the average time needed to replicate a single replicon across cell types. The mean-derived replicon completion time was longer in activated CD8⁺ T cells (125.1 minutes) than in EL4 (71.6 minutes) and MEF (42.1 minutes) (**Figure 2C**). Thus, despite completing their overall S phase approximately twice as fast as control populations, the local replication dynamics of activated CD8⁺ T cells are not faster than that of other cells. These findings demonstrate that neither increased fork velocity nor elevated origin firing density accounts for the rapid S phase in T cells, indicating that the speed of genome duplication in these cells is dictated by higher-order mesoscale organisation.

### Increased Replication Parallelisation in Activated CD8⁺ T Cells

Activated CD8⁺ T cells complete S phase rapidly despite their longer estimated replicon completion times. We asked whether more replication sites were active simultaneously. To visualise active replication sites, we labelled cells with EdU for 10 min and used super-resolution microscopy (**Figure 2D**).

While confocal microscopy is capable of viewing replication foci, super-resolution microscopy allows us to resolve nano-foci within conventional replication foci (Chagin et al., 2016; Pradhan et al., 2024). Nuclear nano-foci numbers were significantly higher in activated CD8⁺ T cells than in either EL4 or MEF (**Figure 2E**). These findings are consistent with more replicons being active in parallel. We next examined how replication activity was distributed across timing domains and within nuclei.

### Replication Timing Architecture is Globally Preserved but Reorganised into Broader Domains

Having demonstrated that activated CD8⁺ T cells operate a higher number of parallel replicons during S phase, we next investigated the higher-order genomic architecture that accommodates this elevated replication parallelisation. One mechanism by which cells can shorten S phase is through a breakdown or flattening of replication timing (RT) organization. For instance, early Drosophila and Xenopus embryos achieve rapid genome duplication with little or no structured replication timing programme (Hyrien et al., 1995). Indeed, loss of the key replication timing regulator RIF1 collapses much of the temporal replication programme and advances late-origin firing, markedly shortening S phase in Drosophila embryos (Seller & O’Farrell, 2018). To test whether a similar loss of temporal regulation drives rapid S phase in activated CD8⁺ T cells, we generated genome-wide RT maps across biological triplicates using our established replication profiling approach (Yehuda et al., 2017). Unlike the embryonic cells of some organisms (Blumenthal et al., 1974; Shermoen et al., 2010), activated CD8⁺ T cells preserved a highly reproducible, structured replication timing programme (**Figure 3A, 3B, Figure S1**). At a global scale, the overall early-to-late RT landscape in activated CD8⁺ T cells correlated strongly with those of EL4 lymphoblasts and primary MEFs (genome-wide Spearman correlations across replicates: CD8^+^ versus EL4, ρ = 0.80–0.87; CD8 versus MEF, ρ = 0.70–0.78; **Figure 3B**), consistent with broad conservation of RT organization across mammalian cell types. It is known in other cell types that early replication timing is generally associated with more open chromatin (Hansen et al., 2010; Klein et al., 2021). We therefore analysed published chromatin accessibility data (Wei et al., 2025) and found that this correlation is preserved in CD8⁺ T cells. (**Figure 3C, S1C, S1D**; genome-wide Spearman’s rho = 0.756). Thus, the fundamental association between chromatin state and the temporal progression of replication is preserved in these rapidly cycling cells. As expected, we did see local RT shifts reflecting cell-type-specific transcriptional identity. Functional enrichment analysis revealed that genes within CD8^+^ earlier regions were specifically enriched for T-cell activation and interferon-response pathways (**Figure S1E**), validating that our RT profiles faithfully capture lineage-specific biological features.

**Figure 3.**
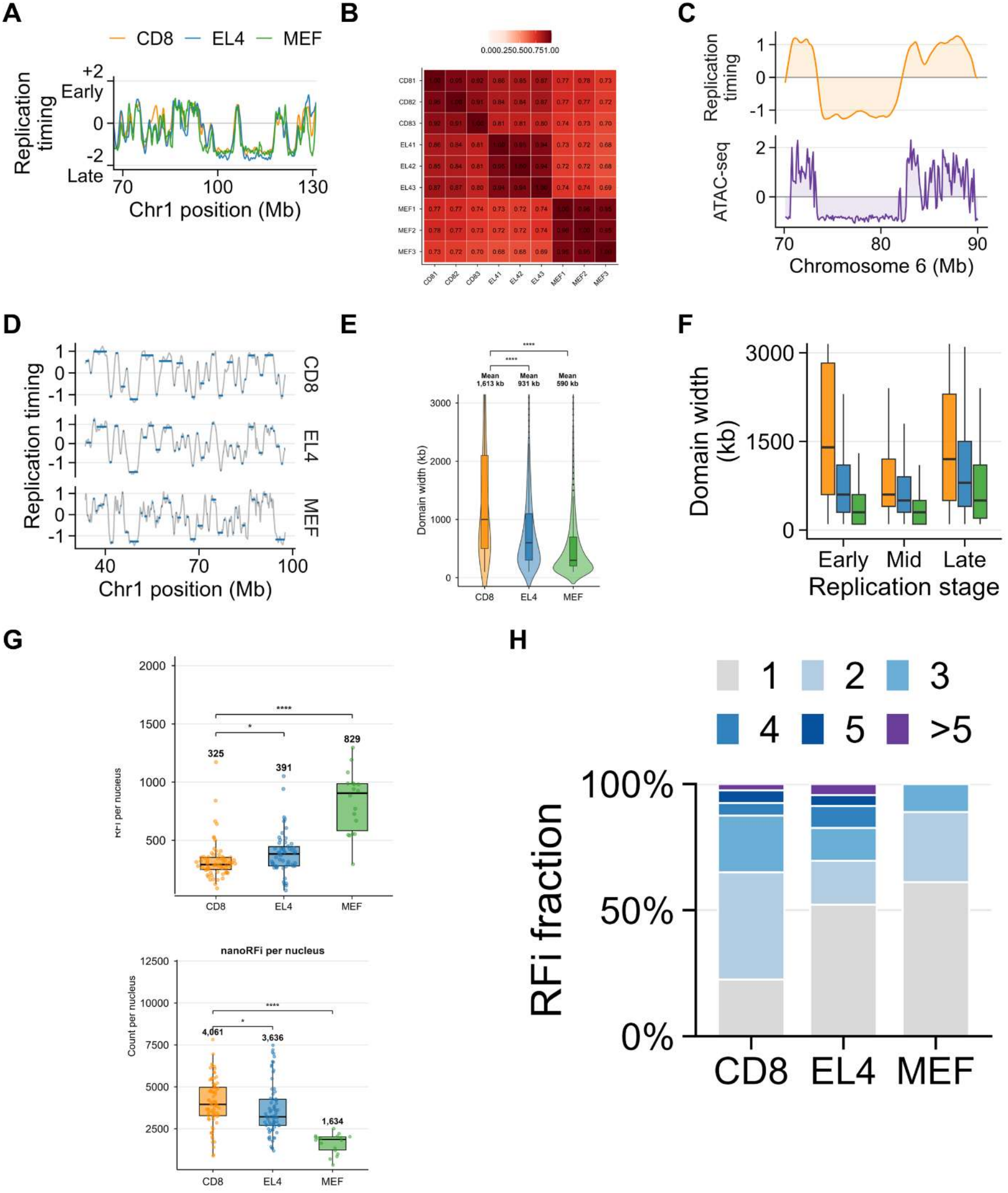
Activated CD8⁺ T cells preserve broad replication timing structure while redistributing it into larger domains. (A) Averaged chromosome 1 replication-timing (RT) profiles from the three replicates for each cell type, overlaid across the fixed 67.1-131.1 Mb window. The displayed axis spans −2 to +2; positive values indicate earlier and negative values later replication timing. (B) Heatmap showing pairwise Spearman correlations calculated across aligned genome-wide RT bins from the nine RT samples. (C) Representative activated-CD8 RT (orange) and ATAC-seq (purple) profiles across chr6:70.1-90.1 Mb. Each track was standardised within the displayed region to compare spatial profiles despite different measurement scales. (D) Representative RT profiles with plateau-based domain segmentation. CTR (domain) annotations are shown with horizontal blue lines. (E) Genome-wide widths of constant-timing domains. Violin and boxplots descriptively show individual domains across all analysed chromosomes, including chrX (CD8⁺, n = 1,133 domains; EL4, n = 1,870; MEF, n = 3,028); printed values are pooled arithmetic means across the displayed domains (1,613, 931 and 590 kb for CD8+, EL4 and MEF, respectively). Formal inference used paired chromosome medians across chr1-chr19. Median within-chromosome ratios were 1.70 for CD8/EL4 and 2.75 for CD8/MEF; exact two-sided chromosome-paired signed-rank sign-flip P = 3.81 × 10⁻⁶ for each comparison. Profile-level comparisons using three profiles per group gave P = 0.10 for each comparison. (F) Domain width across S phase stages. Domains were assigned to early, middle or late timing bins using shared pooled RT tertiles; boxplots are descriptive. Domain counts for CD8/EL4/MEF were 336/626/1,048 in early, 367/648/995 in middle and 430/596/985 in late S phase. Chromosome-blocked global stage-interaction permutation P = 3.00 × 10⁻⁵ for CD8 versus EL4 and 1.00 × 10⁻⁵ for CD8 versus MEF. (G) RFi and nanoRFi counts per nucleus shown with separate native y-scales. These are separate, unpaired datasets; printed values are arithmetic means (RFi: CD8 325, EL4 391, MEF 829; nanoRFi: CD8 4,061, EL4 3,636, MEF 1,634). RFi n = 67/54/18 and nanoRFi n = 75/72/18 for CD8⁺/EL4/MEF. RFi two-sided Welch tests: CD8 versus EL4, P = 0.0421; CD8 versus MEF, P = 1.58 × 10⁻⁷. nanoRFi one-sided equal-variance Student tests (alternative CD8 greater than comparator): CD8 versus EL4, P = 0.0423; CD8 versus MEF, P = 9.96 × 10⁻¹¹. Significance key: ns, P ≥ 0.05; *, P < 0.05; **, P < 0.01; ***, P < 0.001; ****, P < 0.0001. (H) Distribution of super-resolution nano-foci within diffraction-limited replication foci. Stacked bars show the fraction of classified RFi containing each nanoRFi count category.

We next asked how individual replication domains accommodate the requirement for increased replication parallelisation. We segmented the genomic RT signal into constant timing regions (CTRs) using a plateau-based segmentation algorithm (**Figure 3D**; Methods). We calculated median CTR width separately for each of the 19 autosomes in the group-averaged RT profiles. Median width was greater in CD8⁺ cells than in EL4 or MEF cells on every autosome. Across autosomes, the median CD8⁺/EL4 width ratio was 1.70 and the median CD8⁺/MEF ratio was 2.75 (Figure 3E; chromosome-paired *P* = 3.81 × 10⁻⁶ for each comparison). Local RT roughness was also lower in CD8⁺ cells (Figure S2). Domain size varied with replication timing. Whereas early domains were generally the smallest domains in EL4 and MEF, in CD8 cells early domains were the largest (Figure 3F). The strongest domain-width increase occurs in early regions: 2.75-fold for CD8 versus EL4 and 5.50-fold for CD8 versus MEF. This suggests that the domain expansion in CD8 cells is more pronounced in early replication domains. These results show that activated CD8⁺ T cells retain a structured replication timing programme with broader CTRs in the group-averaged profiles.

### Activated CD8⁺ T Cells Exhibit Increased Replication Fork Clustering Within Domains

The broadening of replication timing domains observed in our RT maps indicated that the replication programme in activated CD8⁺ T cells is organised into large temporal units with high replication capacity. Given that their average inter-origin distance was similar to that of MEFs (**Figure 2B**), we hypothesised that individual domains in these cells contain a higher number of replicons. To test this hypothesis, we used a dual-resolution imaging approach combining diffraction-limited wide-field microscopy with super-resolution (SR) microscopy on the same nuclei (**Figure 2D**). In this setup, confocal resolution detects classic replication foci (RFi), which correspond to higher-order replication domains, whereas super-resolution microscopy resolves individual nano-foci within those domains, representing active bidirectional replicons (Chagin et al., 2015, 2016). Quantification of nuclear replication foci via confocal microscopy revealed that activated CD8⁺ T cells contained significantly fewer total RFi per nucleus than either EL4 or MEF control cells (means: CD8 = 325, EL4 = 391, MEF = 829; two-sided Welch tests: CD8 vs EL4, P = 0.0421; CD8 vs MEF, P = 1.58 × 10⁻⁷). (**Figure 3G**). However, as established above, super-resolution analysis of a separate, unpaired set of nuclei demonstrated a substantially higher total count of nano-foci (**Figure 2E**). In the correlative images, more nano-foci were observed within individual RFi in activated CD8⁺ T cells (**Figure 3H**). This distribution is consistent with greater clustering of replication activity within nuclear foci, suggesting that this is a way in which the activated CD8^+^ cells replicate more DNA in parallel.

### Replication Foci Patterns Show Reduced Temporal Segregation

Having established that individual replication domains in activated CD8^+^ T cells contain more replicons, we next investigated how these changes alter the macroscopic spatial organization of nuclear replication throughout S phase. In canonical mammalian cell cycles, pulse-labelling active replication sites with EdU reveals three discrete spatial patterns corresponding to temporal progression: Type I (generally early S; diffuse euchromatic foci throughout the nuclear interior), Type II (generally mid S; perinuclear and perinucleolar-associated regions), and Type III (generally late S; dense heterochromatic clumps of chromocenters) (**Figure 4A**). Manual classification of EdU-labelled confocal images revealed a marked redistribution of spatial patterns in activated CD8^+^ T cells compared to EL4 cells (χ² = 59.7, P = 6.7 × 10⁻¹³). Crucially, approximately half of activated CD8^+^ T cells exhibited an atypical, “blended” phenotype simultaneously combining distinct characteristics of Type II (mid S) and Type III (late S) patterns (51.3% in CD8^+^ T cells vs. 6.9% in EL4 cells; **Figure 4B**).

**Figure 4.**
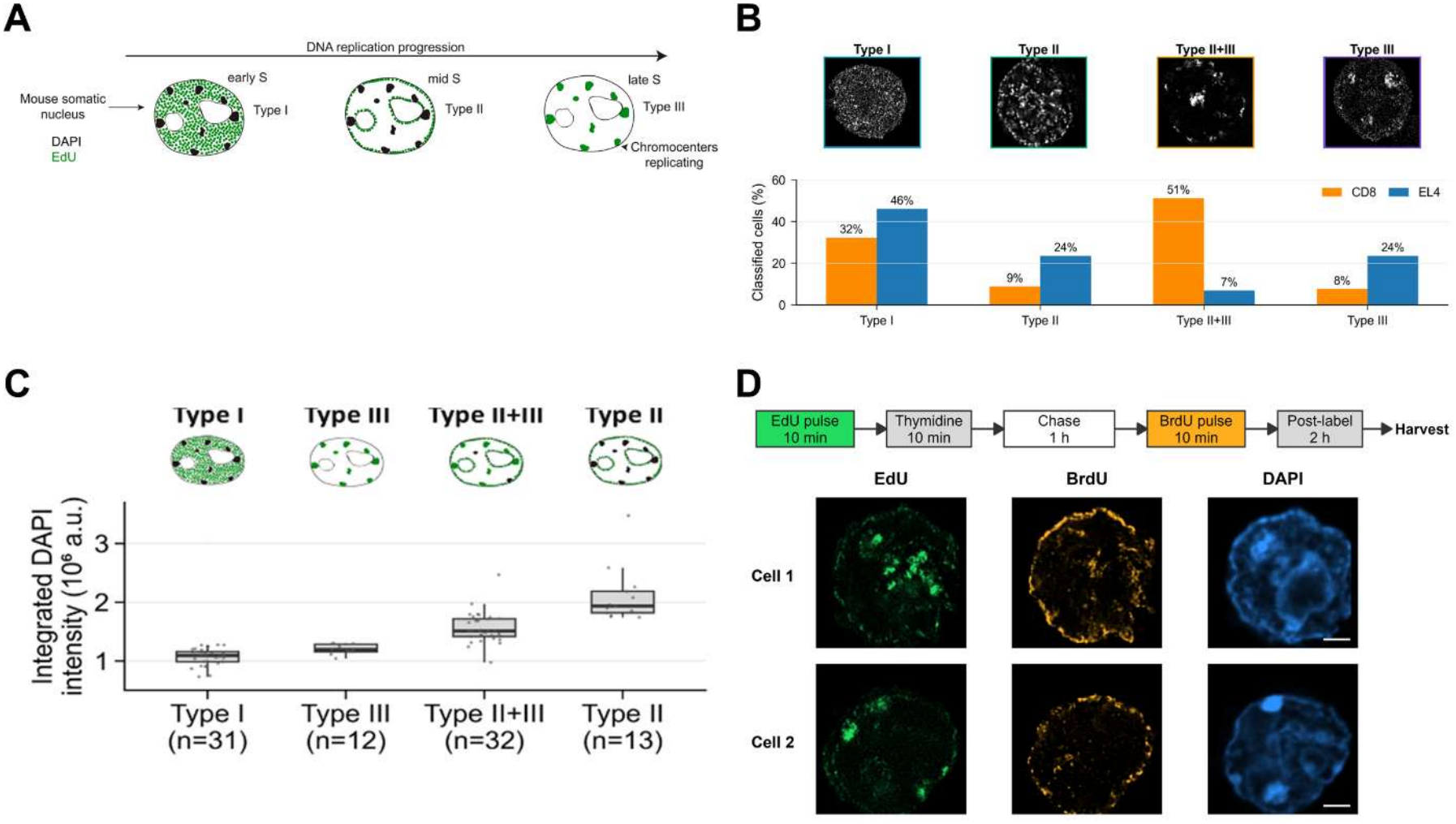
Replication-pattern classes, DNA content and selected pulse-chase-pulse examples in activated CD8+ cells. (A) Canonical spatial patterns of DNA replication in a mouse somatic nucleus, illustrating progression from early S phase (Type I), through mid S phase (Type II), to late S phase (Type III). DAPI is shown in black and EdU in green; late replication includes signal at chromocentres. (B) Representative activated-CD8 nuclei assigned to Type I, Type II, Type II+III or Type III, with corresponding proportions in CD8 and EL4 cells. CD8, n = 158; EL4, n = 102. (C) Integrated DAPI intensity of independently classified activated-CD8 nuclei (Type I, n = 31; Type III, n = 12; Type II+III, n = 32; Type II, n = 13). Every nucleus is shown; boxes indicate median and interquartile range, and whiskers extend to 1.5 x interquartile range. (D) Pulse-chase-pulse scheme and representative single optical sections from two selected CD8 cells. Cells received a 10-min EdU pulse, 10 min in thymidine, a 1-h chase, a 10-min BrdU pulse, and a 2-h post-label interval before harvest. EdU is green, BrdU amber and DAPI blue. Scale bars, 2 µm.

To further characterise the peculiar blended pattern, we calculated the DAPI intensity of the CD8 cells and observed that the blended phenotype exhibited intermediate DNA content between the Type III and Type II populations, appearing to represent a transitional state between III and II phases (**Figure 4C**). Interestingly, type III nuclei had lower DNA content than type II nuclei, suggesting an inversion of the conventional order. A similar reversal of Type II and Type III spatial patterns was recently identified in embryonic stem (ES) cells,(Pradhan et al., 2025). In order to confirm this observation, we performed a pulse-chase-pulse experiment which allows tracking cells in two time points during S phase. Indeed, we found many nuclei in which the typically late pattern (type III) appeared in the early pulse and the typically middle pattern (type II) appeared in the later pulse (see representative cells **Figure 4D**).

Having noted a blurring of the general temporal segregation, we wanted to test whether this physical blending of spatial foci reflects increased inter-compartment interaction at the genomic level. To this end we analysed published Hi-C data from naive and activated CD8^+^ T cells (Wei et al., 2025). In quiescent or standard somatic cells, active euchromatin (Compartment A) and inactive heterochromatin (Compartment B) remain spatially segregated and correlate strongly with early and late replication timing, respectively (Pope et al., 2014). Upon T-cell activation, Hi-C saddle strength fell significantly from 1.548 to 1.063 (Delta = −0.485, empirical p = 0.002; **Figure S6**). Thus, while activated CD8^+^ T cells retain fundamental A/B compartment partitioning, they exhibit increased cross-compartment mixing, demonstrating the reduced compartment segregation associated with the spatial blurring of mid- and late-replication domains. Together, these results indicate that activated CD8^+^ T cells display reduced temporal boundaries between spatial compartments. Increased mixing of A/B compartments, overlapping mid- and late-S replication, are consistent with a replication program in which normally separated chromatin environments are replicated more in parallel, providing a potential mechanism for compressing S phase.

### Quantitative Proteomics Reveals an Unexpanded Replication Factor Pool in Rapidly Cycling CD8⁺ T Cells

Having established that activated CD8⁺ T cells operate more replicons at a given time during S phase (**Figures 2D, 2E**), we next asked whether this elevated replication throughput was supported by increased abundance of the replication machinery, or whether more origins could be activated using the available replication machinery. To address this, we performed quantitative mass spectrometry-based proteomics on FACS-sorted S-phase populations, directly comparing the S-phase proteome of activated primary CD8⁺ T cells to that of EL4 lymphoblasts. Global proteomic profiling revealed extensive differential protein expression between the two cell populations (**Figure 5A**). Gene Ontology analysis showed enrichment of T-cell activation, differentiation, adhesion, and immune-response programs among CD8-high proteins, whereas lipid, organic-acid, and related metabolic programs were relatively enriched in EL4 cells (**Figures 5B**, **S3**). Some of the known markers of activated CD8⁺ T cells, such as GZMB, CTLA4, LAG3, IL2RA, IRF4, TNFRSF18, and CD8B were among the most strongly CD8-enriched proteins (Howden et al., 2019), further increasing our confidence in this data as representative of the true biological condition of the cells.

**Figure 5.**
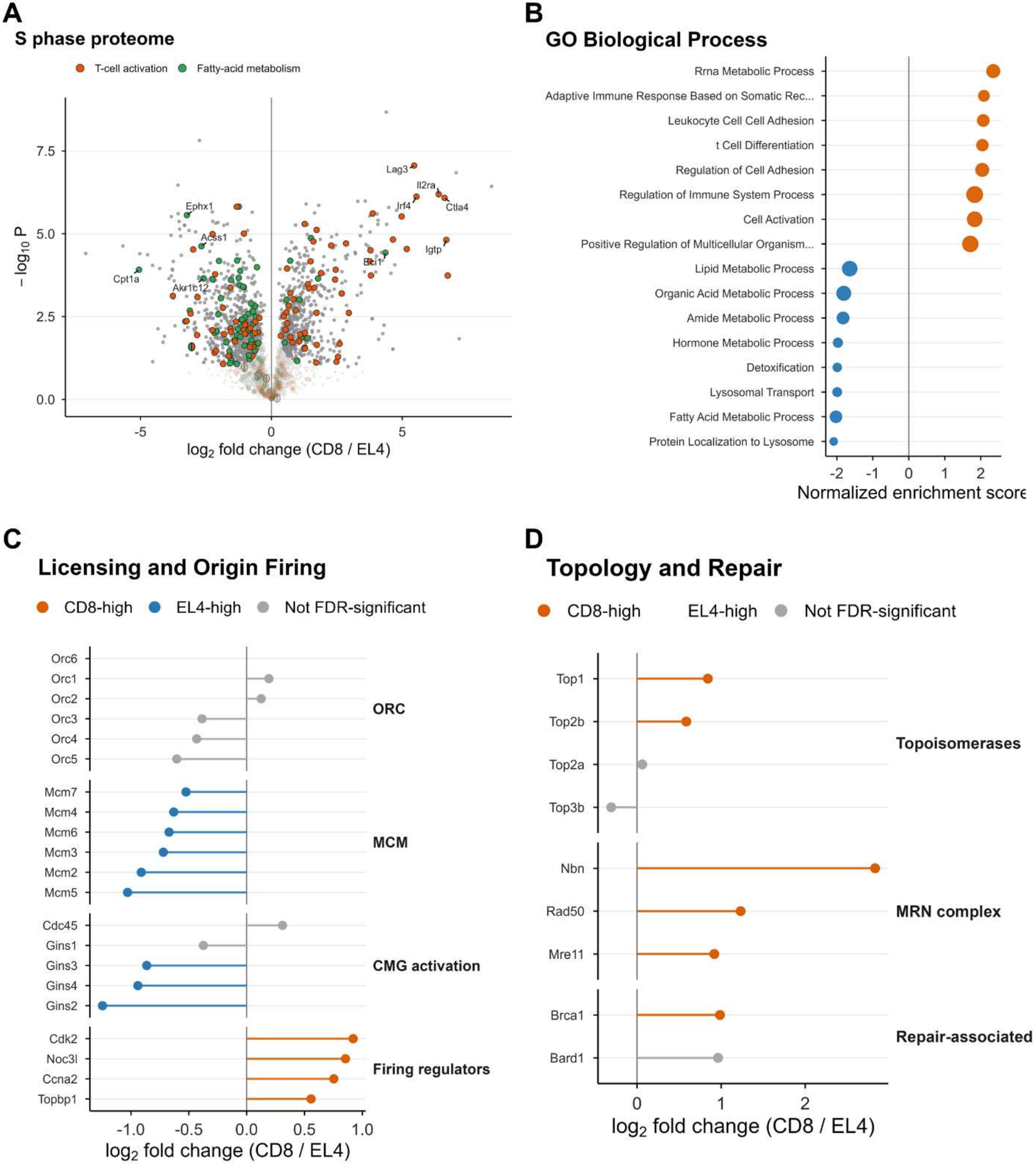
S phase proteomics of activated CD8⁺ T cells versus EL4. (A) Volcano plot from the gene-level analysis comparing FACS-sorted S phase activated CD8⁺ T cells with EL4. Orange and green highlight all measured members of the GO Biological Process gene sets T-cell activation and fatty-acid metabolic process, respectively; split orange-green points indicate shared membership. Saturated points with dark outlines meet the FDR threshold, whereas paler coloured points are non-FDR-significant members. Other proteins are grey, with darker grey denoting FDR significance. Labels identify the five highest-scoring FDR-significant proteins separately within the T-cell-activation-only and fatty-acid-metabolism-only classes, using the fixed |log₂ fold change| × −log₁₀(P) score; shared-membership proteins are not labelled. Ranked-protein GSEA showed enrichment of T-cell activation among CD8⁺-high proteins (NES = 1.91, FDR-adjusted P = 1.33 × 10⁻⁴; 193 measured proteins) and fatty-acid metabolic process among EL4-high proteins (NES = −2.02, FDR-adjusted P = 3.93 × 10⁻⁵; 122 measured proteins). (B) GO Biological Process enrichment using gene-level signed Student t statistics calculated from the selected CD8⁺ and EL4 log₂ LFQ measurements. Positive normalised enrichment scores indicate terms enriched among CD8-high proteins; negative scores indicate terms enriched among EL4-high proteins. (C) Prespecified licensing and origin-firing proteins, plotted as log₂ fold change (CD8⁺ / EL4). Groups show ORC proteins, MCM proteins, CMG activation proteins, and the firing regulators CDK2, CCNA2, NOC3L and TOPBP1. (D) Prespecified topology and repair proteins, plotted as log₂ fold change (CD8⁺ / EL4). Groups show topoisomerases, the MRN complex, and repair-associated proteins.

Targeted inspection of licensing and origin-firing proteins revealed no generalised upregulation of core DNA replication machinery (**Figure 5C**). ORC subunits showed mixed, generally modest changes, whereas MCM2–7 and most measured CMG-assembly components were reduced, although not every individual protein reached statistical significance (**Figure 5C**). This pattern argues against a simple expansion of the bulk licensing and replisome machinery. We did find a significant increase in CDK2 and CCNA2 (fold changes 1.89 and 1.69, respectively). The CCNA2–CDK2 complex promotes S-phase origin firing, so greater abundance is consistent with increased firing capacity. In addition, replication demand may require torsional-stress resolution and DNA-damage-response capacity. There was a higher abundance of TOP1 and TOP2B among topoisomerases (fold changes 1.79 and 1.5, respectively), TOPBP1 among origin-firing regulators (fold change 1.47), and MRN-complex proteins (MRE11 – 1.89, RAD50 – 2.35 and NBN 7.11). MRN proteins participate in the detection, signalling and initial processing of DNA double-strand breaks. The coordinated changes across several measured complex components strengthen the argument that these increases are of physiological importance.

Together, these proteomic analyses indicate that rapid genome duplication in activated CD8^+^ T cells does not rely on a global expansion of the replication machinery. Instead, these cells achieve high replication parallelisation consistent with enhanced origin-activation capacity, accompanied by increased abundance of selected topoisomerases to manage replication-associated topological stress and the MRN complex to manage DSBs that may be a consequence of rapid replication.

## Discussion

In this study, we explored different mechanisms by which cells can achieve rapid DNA replication. Despite completing S phase twice as fast as the control cells, individual CD8⁺ T cells replicons were spaced (IOD) and paced (FR) similarly or slower. This apparent paradox was resolved at the level of genome-wide DNA synthesis. Activated CD8⁺ T cells use massive origin activation to achieve rapid DNA replication, seemingly facilitated by the increase of specific proteins such as CDK2. The relative contributions of replication fork velocity, origin spacing, and origin activation to S-phase duration have long been recognised, but their importance varies considerably between biological systems. Early embryonic cycles in *Xenopus* and *Drosophila*, for example, achieve exceptionally rapid genome duplication in part through closely spaced replication origins and a relatively unstructured replication-timing programme (Blumenthal et al., 1974; Farrell & O’Farrell, 2014; Hyrien & Méchali, 1993). In contrast, activated CD8⁺ T cells retain inter-origin distances comparable to those of MEFs and longer than those of EL4, while replicating DNA at substantially slower or equal fork velocities. Their estimated replicon completion time is therefore considerably longer than that of MEFs and EL4, despite a much shorter overall S phase. Therefore, our current study highlights that the shortest S phases are not necessarily accomplished by the shortest replicons, and emphasises the potential importance of parallelisation of nucleus-wide origin activation.

How might this elevated parallelisation be optimised at an organisational level? We note that there appear to be two complementary methods of this, one employed primarily in early S phase, and a different method in the later stages of S phase. The overall replication timing programme displayed substantial conservation relative to EL4 and MEF cells. This distinguishes their strategy from the near-absence of replication-timing organization characteristic of some early embryonic cycles. Nevertheless, the organization of this programme differs between cell types. Constant-timing regions (CTRs) identified from the population-averaged replication-timing profiles were broader in activated CD8⁺ T cells, particularly among early-replicating regions. At the same time, super-resolution microscopy revealed more active nano-foci within each conventional replication focus. These complementary observations suggest that increased replication parallelisation is associated with a redistribution of replication activity into larger functional units, in which more individual replication sites are active within a given nuclear focus. While the width of the RT domains measured in the RT maps and the microscopically defined replication foci are not measuring the same exact thing directly, the combination of them provides multiple layers of evidence for the increased parallelism which we have seen in activated CD8^+^ T cells.

In later S phase, a second method emerges. In conventional mammalian S phases, replication patterns are commonly classified into early, middle, and late configurations, reflecting changes in the chromatin environments undergoing DNA synthesis. In activated CD8⁺ T cells, however, approximately half of S-phase nuclei displayed an atypical pattern combining features ordinarily associated with middle and late S phase, compared with only a small minority of EL4 cells. The blended pattern had more DAPI content than Type III but less than that of Type II nuclei, supporting a transitional state and a Type III-before-Type II order that differs from the conventional sequence documented in other cells (Pradhan et al., 2024). These findings are consistent with a relaxation or reordering of the conventional spatial sequence of DNA replication, as perhaps also indicated by our analysis of published Hi-C data. A related ordering of pericentromeric and lamina-associated replication, and its disruption after H3K36me3 perturbation, has been reported in mouse embryonic stem cells (Pradhan et al., 2025). Whether the altered spatial sequence in activated CD8⁺ T cells contributes to their short S phase remains to be established. It is particularly striking the degree to which replication timing maps were correlated, despite the differences observed by microscope. Although it is known that late regions of the genome are largely unmappable, due to the large numbers of repeats, we also suggest an additional reason for this discrepancy. If the microscope signal was not produced by all of the regions of replicating DNA, but rather by a smaller subset of specific regions which create the recognisable patterns, without representing all of the replicating DNA, then it is possible that the regions which form the observable middle and late patterns are swapped, but much of the rest of the genome is not. This would explain why overall these regions do not stand out as different in the RT maps.

An important question is how activated CD8⁺ T cells sustain such high replication parallelisation at the molecular level. Surprisingly, quantitative proteomics of S-phase-sorted populations did not reveal a general expansion of core replication machinery relative to EL4 cells. Instead, MCM2–7 proteins and several components involved in CMG assembly were present at lower abundance, while selected proteins associated with replication initiation and progression were enriched. These included CDK2, cyclin A2 (CCNA2), and TOPBP1, together with topoisomerases TOP1 and TOP2B and components of the MRN complex (MRE11, RAD50, and NBN). This pattern suggests that increased replication throughput does not necessarily require a proportional increase in the abundance of licensing and replisome components, but may instead depend on the regulation and utilization of existing replication capacity. The established roles of CDK2-dependent phosphorylation of TRESLIN/TICRR and its interaction with TOPBP1 in promoting origin firing, together with evidence that modulation of this pathway can shorten S phase (Sansam et al., 2015), provide one potential mechanism. More broadly, the selective enrichment of proteins with complementary functions suggests a candidate programme supporting elevated replication parallelisation.

Our findings suggest that rapid replication requires both activating multiple origins in parallel and coping with the resulting replication load. The former of these appears to be facilitated by the increased activity of CDK2, CCNA2, and TOPBP1, and the latter by upregulating topoisomerases (TOP1 and TOP2B) to resolve DNA topological constraints and the MRN complex to resolve DSBs. We propose the term T-cell acceleration module (TCAM) for this putative functional programme.

Importantly, differential protein abundance does not directly establish increased CDK2 activity, and further experiments would be required in order to establish this. TCAM therefore represents for now a mechanistic hypothesis rather than an experimentally validated module

The proposed TCAM provides a framework for investigating whether high replication parallelisation is supported by a recognisable molecular programme across different cell types. In contrast with our findings, recent proteomic comparisons of rapidly proliferating cells have reported increased abundance of numerous replication-associated proteins in activated T cells and embryonic stem cells relative to fibroblasts (Lewis et al., 2026), suggesting that expansion of replication machinery can accompany the transition to rapid proliferation. Our findings do not necessarily contradict this observation. Instead, they indicate that the relationship between replication-factor abundance and S-phase duration depends on the cellular comparison being made. Importantly, rapid cell proliferation does not necessarily entail an abbreviated S phase. Embryonic stem cells, for example, achieve short cell cycles primarily through contraction of the gap phases, while maintaining S-phase durations comparable to those of many somatic cells. In addition, a comparison between activated CD8⁺ T cells and EL4 lymphoblasts reveals substantial differences in replication throughput without a corresponding generalised increase in core replication factors. Our EL4 control cells may already have more replication factors than the fibroblasts studied by Lewis and colleagues. These comparisons suggest that increasing replication-factor availability alone may be insufficient to shorten S phase. This distinction also raises a broader question about the physiological limits of replication parallelisation. Increasing the number of simultaneously active replication sites may place additional demands on nucleotide supply, DNA topology, coordination with transcription, and replication-fork maintenance. Activated T cells undergo extensive metabolic reprogramming to support clonal expansion, but whether their unusually high replication throughput imposes a measurable cost in replication stress or genome stability remains unknown. Perturbing the TCAM module, while directly measuring origin activation, S-phase duration, and DNA damage, will be necessary to establish which components are required for this replication programme and which changes represent adaptations to its demands.

Together, our findings identify increased replication parallelisation as a defining feature of the exceptionally short S phase of activated CD8⁺ T cells. Rather than accelerating individual replication forks or substantially reducing origin spacing, these cells sustain greater genome-wide DNA synthesis through the simultaneous activity of more replication units. This elevated throughput is accompanied by changes in the mesoscale and spatial organization of replication and by selective differences in proteins associated with origin activation and genome maintenance, without a generalised increase in core replication machinery. Although the mechanisms coordinating these changes remain unresolved, our results demonstrate the importance of distinguishing the kinetics of individual replicons from the collective organization of genome duplication. They suggest that the temporal and spatial deployment of replication activity represents an important level of regulation through which mammalian cells can achieve markedly different S-phase durations while retaining an organised replication programme.

## Methods

### Mice and animal welfare

Experiments were performed using C57BL/6J wild-type mice (The Jackson Laboratory, strain 000664) (RT) and C57BL/6-Tg(TcraTcrb)1100Mjb/J (OT-I) mice (The Jackson Laboratory, strain 003831). Individual experiments used splenocytes obtained from one or two mice.

Mice were maintained and bred under specific-pathogen-free conditions in the Hebrew University Medical Faculty animal facility, with controlled temperature, humidity and light/dark cycles and ample access to food and water. Animal health and welfare were monitored by the veterinary staff of the animal facility. All animal experiments were performed in accordance with Hebrew University Institutional Animal Care and Use Committee regulations under approved protocol OPRR-A01-5011. The minimum number of animals required for each experiment was used, and efforts were made to minimize animal suffering.

Prior to tissue collection, mice were anesthetised by intraperitoneal administration of ketamine and xylazine. Deep anaesthesia was confirmed by the absence of a leg-jerk reflex, after which cervical dislocation was performed.

### Splenocyte isolation and T-cell activation

Spleens were collected and processed to obtain splenocyte suspensions. Red blood cells were lysed using red blood cell lysis buffer (Gibco A10492-01) according to the manufacturer’s instructions. Cells were subsequently washed and counted using a DeNovix CellDrop BF brightfield cell counter.

Mouse T cells were activated using purified anti-CD3ε antibody (clone 145-2C11, BioLegend) and anti-CD28 antibody (clone 37.51, BioLegend). For proliferation assays, cells were activated with soluble anti-CD3ε at 1 µg/mL and anti-CD28 at 0.5 µg/mL.

Activated splenocytes were maintained in RPMI (Sigma Aldrich, 11875093) containing 10% Foetal Bovine Serum (Gibco), 2 mM Glutamine (Sartorius, 03-042-1B), 100 U/mL penicillin-streptomycin (Sartorius, 03-031-1B) and 50 µM β-mercaptoethanol (β-ME). The mouse T lymphoblast cell line EL4 (ATCC TIB-39) was cultured in the same medium as activated splenocytes but without anti-CD3ε or anti-CD28 stimulation.

### MEF and EL4 cell culture

Mouse embryonic fibroblasts (MEFs) were maintained in DMEM (Sigma) with 20% inactivated foetal calf serum (Sigma), 1 mM L-glutamine, 100 U/mL penicillin and 100 µg/mL streptomycin.

### CellTrace proliferation assay

Prior to activation, mouse splenocytes were labelled for 20 min at 37°C using CellTrace Violet Cell Proliferation Kit (Molecular Probes/Thermo Fisher Scientific, C34571) at a 1:100 dilution. Cells were then cultured in flat-bottom 24-well plates at 2 × 10⁶ cells per well and activated with soluble anti-CD3ε (1 µg/mL) and anti-CD28 (0.5 µg/mL).

CellTrace fluorescence distributions were analysed by flow cytometry to follow successive cell divisions. CellTrace Violet is retained within labelled cells and distributed approximately equally between daughter cells, causing fluorescence intensity to decrease by approximately half with each division. Successive generations therefore produce peaks of progressively lower fluorescence intensity and by counting the number of peaks of CellTrace staining we can count how many divisions the cells have undergone. The CellTrace peaks were counted at two timepoints and the difference in number of peaks between these two timepoints was taken to be the number of generations that cells had undergone during this time. Peaks were defined by the FCS Express 7 proliferation peak calling tool.

### DNA quantification

To assess whether DNA content changed during activation, cells were sampled immediately after activation (0 h) and 93 h after activation. At each time point, 3*20,000 cells were isolated by flow cytometric sorting using AriaIII FACS machine. DNA was extracted using DNeasy blood and cell kit (Qiagen). DNA content in the sorted cell populations was quantified by Qubit fluorometry and compared between the two time points.

### Flow cytometry and cell sorting

Cells were fixed in 1% paraformaldehyde in PBS for 20 min at room temperature, washed with PBS and permeabilised in 0.1% saponin for 20 min at 4°C.

Flow-cytometric measurements were acquired using a CytoFLEX Flow Cytometer with data being captured and processed using the CytExpert Software (Beckman Coulter, Inc). Analysis was conducted using FCS Express 7. Cell sorting was performed using a BD FACSAria III.

For identification of CD8⁺ T cells, cells were stained using anti-CD8α antibody (clone 53-6.7, BioLegend) at a 1:500 dilution.

Cellular DNA content was measured using DAPI (Sigma, 1 µg/mL in PBS), or propidium iodide (PBS with 50 µg/mL propidium iodide (Sigma) and 50 µg/mL RNase A (Sigma)), as appropriate to the individual experiment. Cells were filtered through a 35 µm mesh into a new 5 mL polystyrene tube (BD). Events were selected sequentially based on an FSC/SSC gate, singlet gate,(FSC-W) and in the case of the T cells, CD8 Alexa Fluor 488-A. EdU-positive events were defined by Alexa Fluor 647-A levels, with a cutoff based on the visually observable peaks. Cell-cycle gates were manually defined from DNA-content distributions to distinguish G1-, S- and G2/M-phase populations.

### Double Replication labelling

Activated CD8⁺ T cells from two OT-I mice were cultured using six BRAND Transwell inserts (PET membrane, 0.4 µm, REF 782710) in 24-well plates. The inserts allowed medium exchange without disturbing the splenocyte culture. For pulse-chase-pulse labelling, cells were incubated with 10 μM EdU for 10 min, followed by 50 μM thymidine for 10 min and a 1 h chase. Cells were then labelled with 100 μM BrdU for 10 min, chased for a further 2 h, and harvested. Transwell transfer was used to exchange cells into other wells with activated splenocytes during the chase periods, minimizing carryover between labelling steps, while maintaining an activation environment for the splenocytes throughout the process. CD8+ cells were processed by FACS before slide preparation, with approximately 50,000 cells targeted per sample.

### Super-resolution microscopy

For super-resolution microscopy of fixed cells, 3D z-stack images were acquired with the Zeiss LSM 900 Airyscan system (Zeiss, Germany) equipped with a C Plan-Apochromat 63x oil objective (NA: 1.4) and an Axiocam 820 mono SONY IMX541 CMOS camera with an Airyscan detector for high-speed stack acquisition at a lateral resolution of approximately 120 nm. Fluorophores were excited using the 470 nm, 561 nm, and 640 nm laser lines, respectively, and detected in ranges of 490-575 nm, 565-620 nm, and 650-700 nm. For each sample, regions containing S-phase cells were selected based on the BrdU/EdU signal, and a z-stack of 40 to 60 image slices with an interval of 0.15 µm was acquired for each region. For correlative microscopy analysis, raw images were taken in Airyscan mode and further processed with Airyscan joint deconvolution to generate super-resolved images in Zen software (Zeiss, Germany).

### Quantification of nanoRFi/RFi and correlative microscopy analysis

Super-resolution and correlative microscopy analysis used previously described Fiji scripts (Pradhan et al., 2024; Schulte et al., 2026). First, all 16-bit images were converted to 8-bit using the script “ASJD_16_to_8_bit.ijm” before analysis. 3D nuclei were segmented using the DAPI signal to define the nuclear ROI. The 3D stack of the DAPI channel was processed with a Gaussian filter (pixel radius = 2) and normalised (process > enhance contrast > saturated pixels = 0). The nucleus was segmented with 3D nuclei segmentation in the 3Dsuite plugin, a binary image was created, and further processed with dilations, fill holes, and erode (see script “Batch_DAPI_Segmentation_Process_3D.ijm”). This ROI was applied to all the channels to define the ROI using the image calculator, applying “min” between the DAPI mask and the channel of interest (see script “Image_Calculator_Min_Stack.ijm”). All DAPI masks were manually cross-checked for suboptimal DAPI segmentation. For quantification of RFi and nanoRFi corresponding to replicons (3D spot quantification), a combined approach of threshold and cluster-based segmentation was performed for the 3D spot segmentation. First, the 3D stack was processed using a mean filter (pixel radius = 1) and normalised. The FindStackMaxima Macro (https://imagej.nih.gov/ij/macros/FindStackMaxima.txt) was used to find all the local maxima. The corresponding voxels of 3D Maxima were extracted from the processed image using the Image Calculator, which was used as a seed (“Image_Calculator_Min_Stack.ijm”). The seed and processed images were used to segment the foci in 3D spot segmentation (3D suite) using a Gaussian fit to determine the intensity value, used as the threshold to stop the voxel clustering. The segmented objects were further processed with a 3D watershed split (3D suite) to separate the closely clustered RFi/replicons/spots. This was imported into the 3D ROIManager (3D suite) for further quantification and measurements. For 3D spot quantification, the 3D numbering plugin was used (RFI_or_Object Quantification_in_ROI_DAPI_MASK.ijm), where the number of 3D spots was measured inside a single nucleus. For correlative microscopy analysis, confocal versus processed images (Airyscan Joint Deconvolution) were used. Segmented replication foci in both resolutions were quantified as described above and compared with each other.

### NanoRFi within RFi analysis of replication synchrony by correlative microscopy

To quantify replication synchrony, correlative image analysis was performed as described above. The EdU-labelled replication foci were segmented in both confocal and super-resolved images. Then, the masked replication foci in confocal resolution (RFi, corresponding to replication domains) were used as individual masks for quantification of nanoRFi (single replicons) in super-resolved images. This quantification yielded the number of nanoRFi within individual RFi for each segmented RFi in a single cell nucleus. Then, the replicons were further classified as single (1 nanoRFi within 1 RFi), or multiple, with 2, 3, 4, 5, and more than 5 nanoRFi within a single RFi. The fraction of each of these categories per condition was plotted using RStudio.

### Replication-pattern classification coupled to chromatin compaction analysis

EdU-labelled nuclei were classified according to their spatial replication pattern as Early (Type I), Middle (Type II), Blended (Type II+III) or Late (Type III). This classification was performed based on the association of EdU signal to different DNA compaction classes (Euchromatin, facultative heterochromatin, and constitutive heterochromatin), as performed in (Pradhan et al., 2025) and described in detail in (Pradhan & Cardoso, 2023). The different chromatin compaction classes were separated based on the following chromatin compaction analysis: only 16-bit super-resolved images were analysed using the “Nucim” library available on the platform “R” to subdivide voxels inside individual nuclei into chromatin compaction classes and mapping signals from other channels to individual compaction classes. First, the DAPI channel was segmented and used to mask the region of interest. Individual voxels within a single nucleus were assigned to a specific compaction class based on the probability of this voxel belonging to the same class computed from a hidden Markov random field (HMRF) stochastic model, classifying the DNA in the nuclei into seven different compaction classes, where the first four classes represent active nuclear compartment (ANC), and last three classes represent chromatin inactive nuclear compartment (INC). Spots from EdU channel were further mapped into these subclasses based on a combined threshold and intensity method, where first the spots were segmented with the threshold method, followed by an intensity weighted calculation of the relative fraction, leading to more intense signals having a larger impact and low-intensity signals having less impact. Differences in the distribution of replication-pattern classes between cell types were assessed using a chi-square test.

### DNA fibre analysis and replicon completion time

DNA combing analysis was performed as described in a recent preprint from our lab (Kamar et al., 2026), based on an older protocol (Kaykov et al., 2016). Briefly, unsynchronised cells were pulse-labelled with 25 μM IdU for 30 min, followed by 600 μM CldU for an additional 30 min. Cells were then cultured for a further 1.5 h. The label was left in the culture to avoid disturbing splenocyte activation. Cells were harvested and embedded in 2% low-melting-point agarose plugs. The plugs were incubated for 48 h at 50°C in digestion buffer containing 1% N-lauroylsarcosine, 0.2% sodium deoxycholate, 10 mM Tris-HCl (pH 7.5), 100 mM EDTA, and 1 mg/mL proteinase K. Following digestion, the plugs were incubated overnight in TE ×50 (Tris-EDTA) and stored at 4°C.

Prior to DNA combing, the plugs were washed three times with TE ×1 and once with 50 mM MES (pH 6.0). The plugs were then dissolved in 50 mM MES (pH 6.0) containing 100 mM NaCl. DNA fibres were combed onto Genomic Vision combing slides (CliniSciences, COV-002-RUO) and denatured with 1 M NaOH.

For detection, slides were incubated with the following primary antibodies: rat anti-BrdU (Abcam, ab6326; 1:200), mouse anti-BrdU (BD Biosciences, 347580; 1:20), and anti-DNA antibody (DSHB, AB 10805144; 1:20). The corresponding secondary antibodies were goat anti-mouse Alexa Fluor 647 (Jackson ImmunoResearch, 115-605-166; 1:400), goat anti-rat Alexa Fluor 594 (Thermo Fisher Scientific, A-11007; 1:400), and anti-mouse IgG2a Alexa Fluor 488 (Thermo Fisher Scientific, A-21131; 1:500).

Slides were imaged using a fluorescence microscope, and DNA fibres were manually analysed using Olympus cellSens software. In our experiments, cells were sequentially pulse-labelled with IdU and CldU, detected as red and yellow tracts, respectively, while single-stranded DNA (ssDNA) was stained in green.

Fork rate and inter-origin distance measurements were performed as described in the Kamar et al preprint. Replicon completion time was estimated from the measured fork rates and inter-origin distances according to

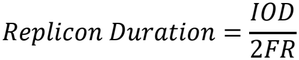

where the factor of two accounts for bidirectional fork progression from an origin. Uncertainty was estimated by independently resampling the fork-rate and IOD measurements to generate bootstrap 95% confidence intervals.

### Replication-timing sample preparation and sequencing

Genome-wide replication-timing profiles were generated and analysed broadly according to our previously published protocol (Yehuda et al., 2017). For each sample, 100,000 G1-phase cells and 100,000 S-phase cells were isolated using a BD FACSAria III on the basis of PI DNA-content intensity. Sorting was performed at an instrument flow-rate setting of 1, and cells were collected into 1.5-ml Protein LoBind tubes (Eppendorf) and transferred to ice.

DNA was extracted using the DNeasy® kit (Qiagen) and initially eluted in 200 µl elution buffer with EDTA (AE buffer, Qiagen). DNA was concentrated using 1.8× Agencourt AMPure XP beads (Beckman Coulter) and eluted in 50 µl of elution buffer (EB buffer Qiagen). DNA concentrations were measured using the Qubit dsDNA High Sensitivity Assay Kit (Thermo Fisher Scientific).

DNA was fragmented using an M220 Focused-ultrasonicator (Covaris) at 50 W and 20% duty factor for 120 s at 20°C, with the aim of obtaining an average fragment size of approximately 250 bp. Fragment sizes were assessed using D1000 or D1000 High Sensitivity ScreenTape on an Agilent 2200 TapeStation system.

Sequencing libraries were prepared using the KAPA HyperPrep kit (Roche) and sequenced using an Illumina NovaSeq X platform for 150-bp single-end, at a depth of 10 million reads per sample.

### Replication-timing data analysis

Replication-timing sequencing reads were aligned to mm10/GRCm38 using Bowtie2, with PCR duplicates removed. The genome was divided into variable-width bins containing 200 G1-phase reads, and corresponding S-phase reads were counted to calculate S/G1 ratios. RT values were standardised within each sample, smoothed using LOWESS (frac = 0.3), and linearly interpolated onto common 100-kb genomic coordinates. Higher RT values indicate earlier replication.

Three biological replicates were analysed for activated CD8⁺ T cells, EL4 cells and MEFs. Pairwise similarity was assessed using Spearman correlation across aligned 100-kb bins.

Differential RT was assessed for CD8 versus EL4, CD8 versus MEF and EL4 versus MEF using a Gaussian likelihood-ratio test at each 100-kb window, incorporating within-group replicate variance. Contiguous differential regions were defined using stringent seed windows extended through adjacent windows passing a more permissive threshold. Chromosome X and Y were excluded from this analysis. For each cell type, the three biological-replicate RT profiles were averaged in 100-kb genomic bins and segmented separately by chromosome. Adjacent-bin first differences exceeding the standard deviation of their distribution defined upward or downward timing transitions; remaining bins formed constant-timing segments. Consecutive constant bins were designated CTR domains, and their width was the number of bins multiplied by 100 kb. Shared pooled RT tertiles assigned Early, Middle and Late classes.

Figure 3E displays individual CTR-domain widths across all analysed chromosomes, including chrX, as a descriptive distribution. For formal comparisons, median CTR width was calculated per cell type on each of the 19 autosomes. The reported CD8/EL4 and CD8/MEF fold changes are the medians of the 19 within-chromosome width ratios. Two-sided exact chromosome-paired sign-flip tests were applied to signed ranks of the log₂ ratios; the reported P values were not additionally adjusted for multiple comparisons. This test assesses consistency across genomic blocks in the group-averaged profiles.

Local roughness is the median absolute deviation of first differences between adjacent 100 kb RT bins, calculated by chromosome for each replicate and aggregated across replicates. Figure S2 reports unadjusted chromosome-paired t-tests.

### ATAC-seq analysis

Activated CD8⁺ T-cell RT and ATAC-seq signals were compared in matched 100-kb genomic windows. Public ATAC-seq data were from activated mouse CD8⁺ T-cell samples GSM8128799 and GSM8128800 in GSE260962.

### Hi-C Compartment Analysis

Published Hi-C data from naïve and activated wild-type mouse CD8⁺ T cells from (Wei et al., 2025) were analysed using the deposited processed .hic files GSE268370_naive_0.8.allValidPairs.hic and GSE268370_activated_WT.allValidPairs.hic; raw reads were not reprocessed. KR-normalised autosomal cis contacts were extracted at 250-kb resolution using strawr in R and converted to distance-normalised log₂ observed/expected values. For each chromosome, PC1 was calculated from log₂(observed/expected + 1) contact-correlation matrices and oriented so that positive values correlated with GENCODE vM25 protein-coding TSS density, independently of RT. Naïve and activated PC1 values were standardised within chromosome and averaged to define a shared B-to-A compartment axis. B-like and A-like bins were each divided into 25 quantiles, producing a shared 50 × 50 saddle matrix; bins without finite PC1/quantile assignments and invalid off-diagonal cis contacts were excluded. Compartment segregation was quantified as mean within-compartment enrichment minus mean cross-compartment enrichment, mean(AA, BB) − mean(AB, BA), on the log₂ observed/expected scale. Confidence intervals and empirical two-sided P values were estimated using 1,000 chromosome-level bootstrap resamples.

### Protein mass spectrometry

Proteomic analysis was performed at the Stein Family Mass Spectrometry Centre, Silberman Institute of Life Sciences, Hebrew University of Jerusalem.

Activated CD8⁺ T cells were collected 43 h after activation and sorted using a BD FACSAria III. CD8⁺ cells in S phase were selected on the basis of CD8 staining and DAPI DNA content. EL4 cells were similarly sorted to isolate an S-phase population. 300,000 cells were collected for each sample.

Following sorting, cells were lysed in 5% SDS in 25 mM Tris-HCl, pH 8.0. After 30 min, samples were heated to 95°C for 5 min and subsequently frozen until further sample preparation and mass-spectrometric analysis.

Mass-spectrometry data were searched using MaxQuant against the mouse UniProt database used for the analysis, documented as containing 54,707 annotated and predicted protein sequences. Relative protein abundance was calculated using the MaxLFQ label-free quantification algorithm (Cox et al., 2014).

The primary comparison used activated CD8⁺ T cell samples 1, 2, 3, 5 and 6 and EL4 samples 1, 2 and 3; CD8-4 was excluded after a technical failure. After retaining rows with finite log₂ fold changes, workbook P values and calculated Student t statistics, 3,825 protein groups remained. Fold changes, P values and FDR-significance flags displayed in Figure 5A were taken from the workbook.

Ranked Gene Ontology Biological Process enrichment was performed in R 4.4.1 using fgseaMultilevel from fgsea 1.30.0. Genes were ranked using the ordinary Student’s t statistic reconstructed from the LFQ measurements, with positive values indicating higher abundance in activated CD8⁺ T cells and negative values indicating higher abundance in EL4 cells. GO Biological Process gene sets were taken from the mouse-native MSigDB 2026.1.Mm release via msigdbr 26.1.0. Gene sets containing 15-500 measured genes were tested, and enrichment P values were adjusted using the Benjamini-Hochberg method. Redundant significant terms were collapsed using fgsea::collapsePathways on BH-significant terms, retaining representative pathways based on leading-edge overlap.

Semicolon-separated gene names were expanded; when several protein groups mapped to the same gene, the group with the greatest absolute t statistic was retained, yielding 3,972 unique gene-symbol ranks. Of the 1,886 terms tested, 52 significant terms remained after pathway collapse (Figure S3).

### Statistical analysis

Statistical analyses were performed using R version 4.4.1. Statistical tests are specified in the corresponding figure legends.

Two-sided tests were used unless otherwise specified. Multiple-testing correction was applied where indicated.

## Supplementary Figures

**Figure S1.**
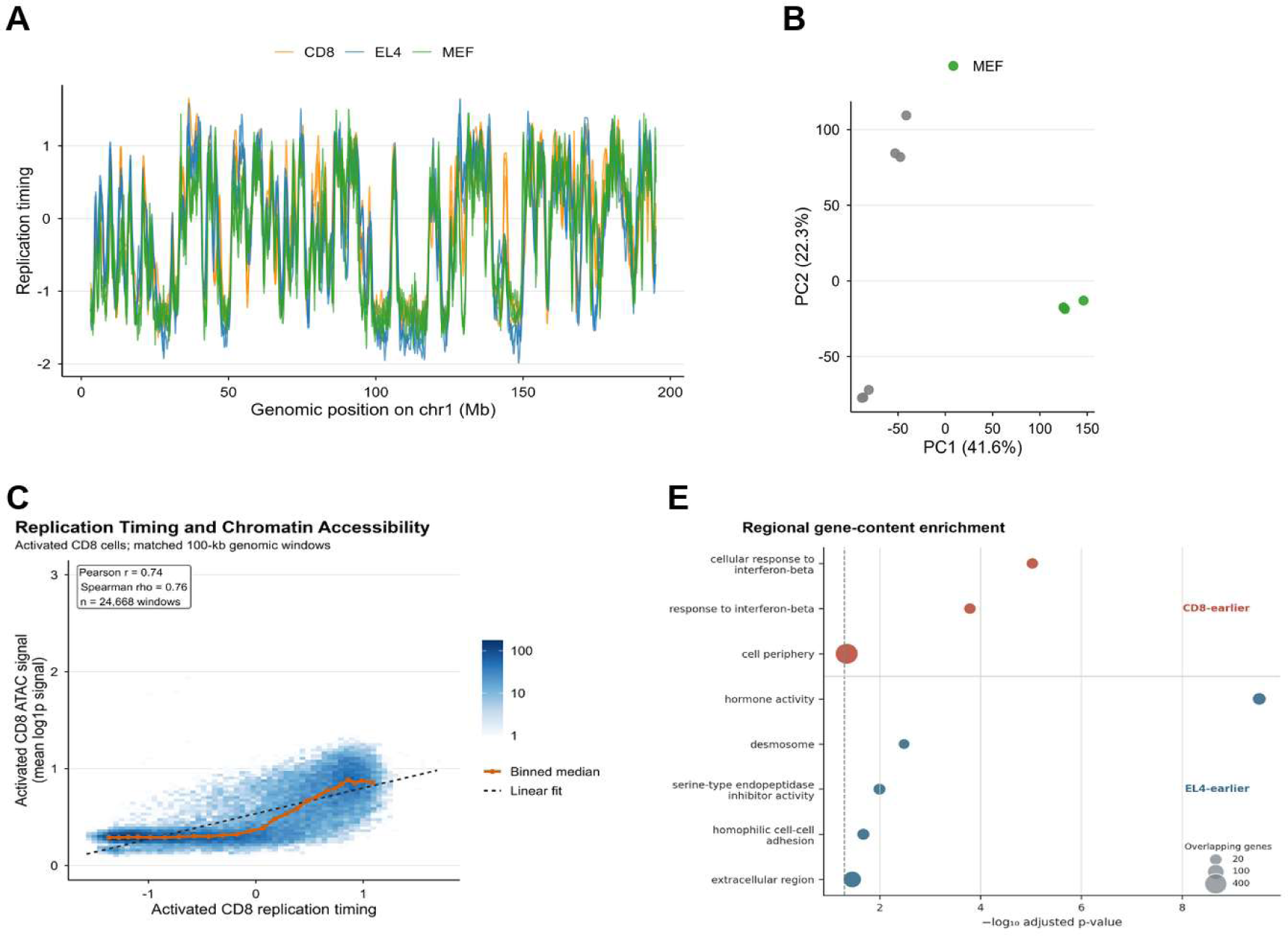
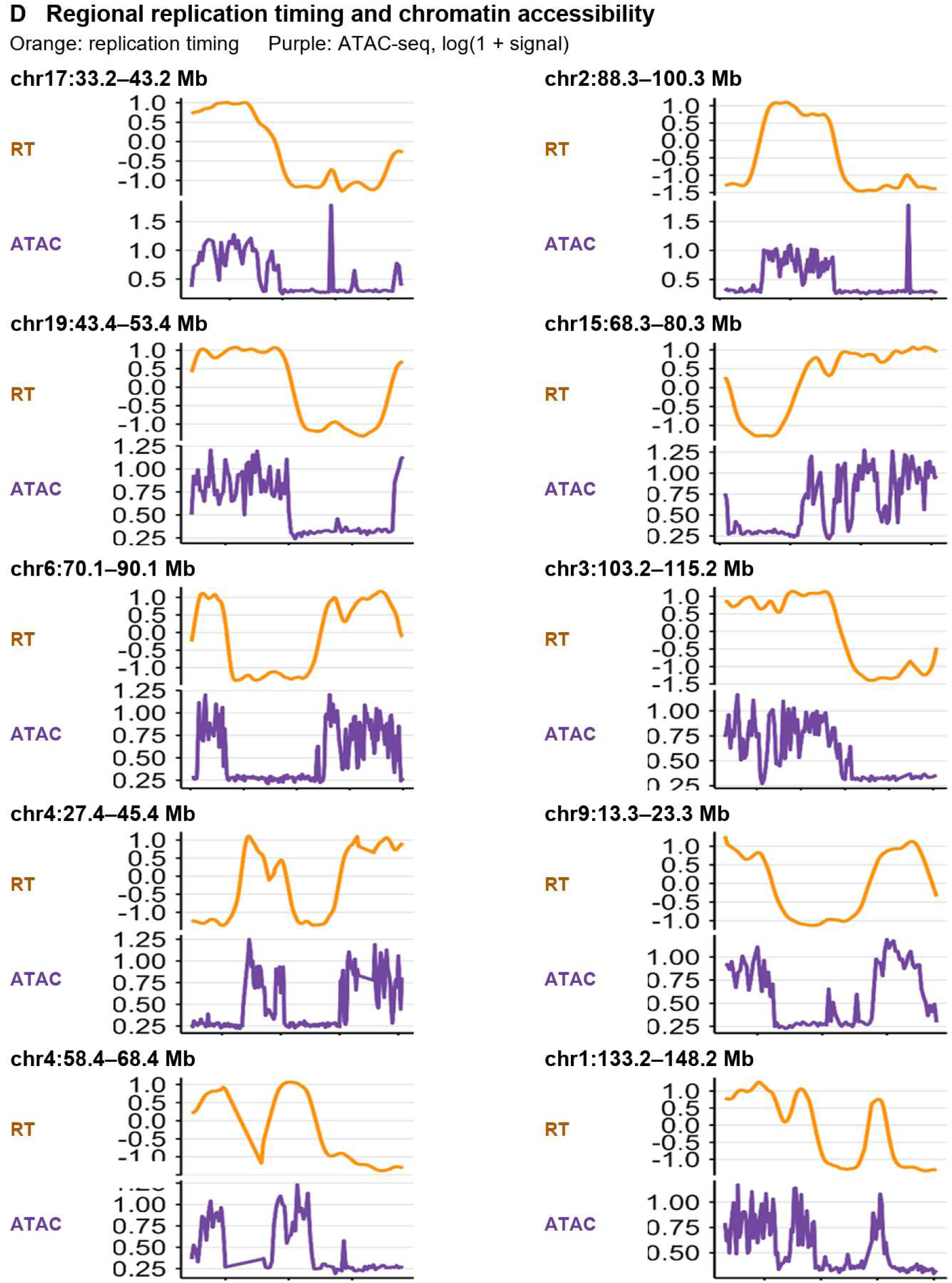
Replication-timing quality control, RT–ATAC analyses and regional gene-content enrichment. (A) Chromosome 1 RT profiles for all nine samples: three activated CD8⁺, three EL4 and three MEF replicates. (B) Principal-component analysis of the nine genome-wide RT profiles. Points represent biological samples and green identifies MEFs and grey marks the CD8⁺ and EL4 samples; axes report the variance explained by PC1 and PC2. (C) Window-level relationship between activated-CD8 RT and activated-CD8 ATAC-seq signal in aligned 100-kb genomic windows. Hexagons show window density, the orange line and points show binned medians, and the dashed line is a linear fit. Pearson and Spearman correlations and n are shown; the y display is limited to 0–3, while correlations use all finite windows. (D) Ten selected genomic regions comparing activated CD8⁺ RT (orange) and log(1 + ATAC-seq signal) (purple). Genomic intervals are given above each pair of tracks. (E) GO Biological Process enrichment among genes located in regions that replicate earlier in activated CD8⁺ T cells (orange) or earlier in EL4 cells (blue). The x axis is −log₁₀ of the adjusted enrichment P value; point size is the number of overlapping genes. The dashed line marks adjusted P = 0.05.

**Figure S2.**
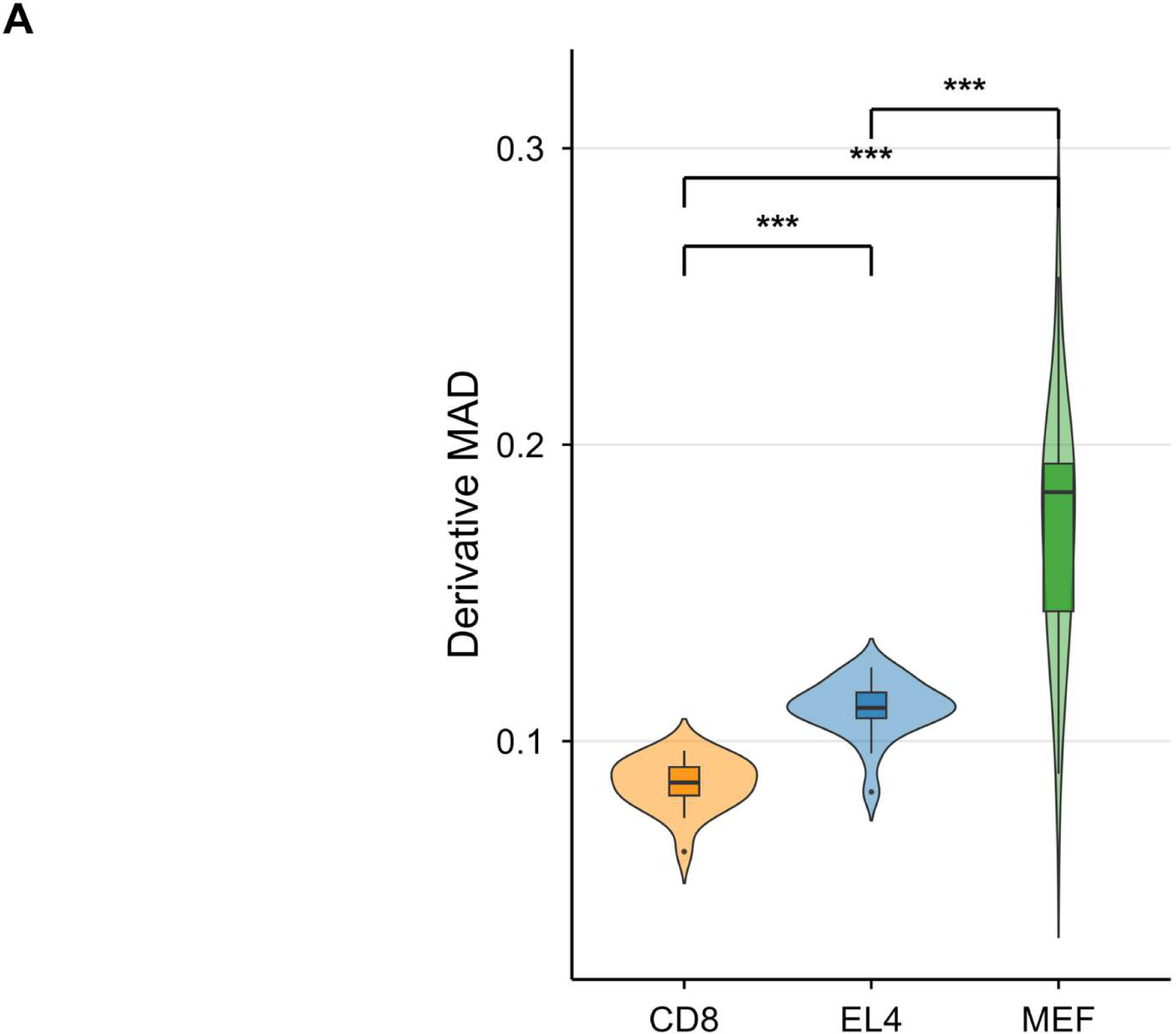
Local roughness of replication-timing profiles. (A) For each autosome and cell type, local RT roughness was calculated as the median absolute deviation (MAD) of consecutive-window RT differences. Higher values indicate that the RT profile was less uniform. Paired chromosome-level t tests, unadjusted: CD8⁺ vs EL4, P = 1.51 × 10⁻¹⁰; CD8⁺ vs MEF, P = 2.57 × 10⁻⁹; EL4 vs MEF, P = 1.26 × 10⁻⁷.

**Figure S3.**
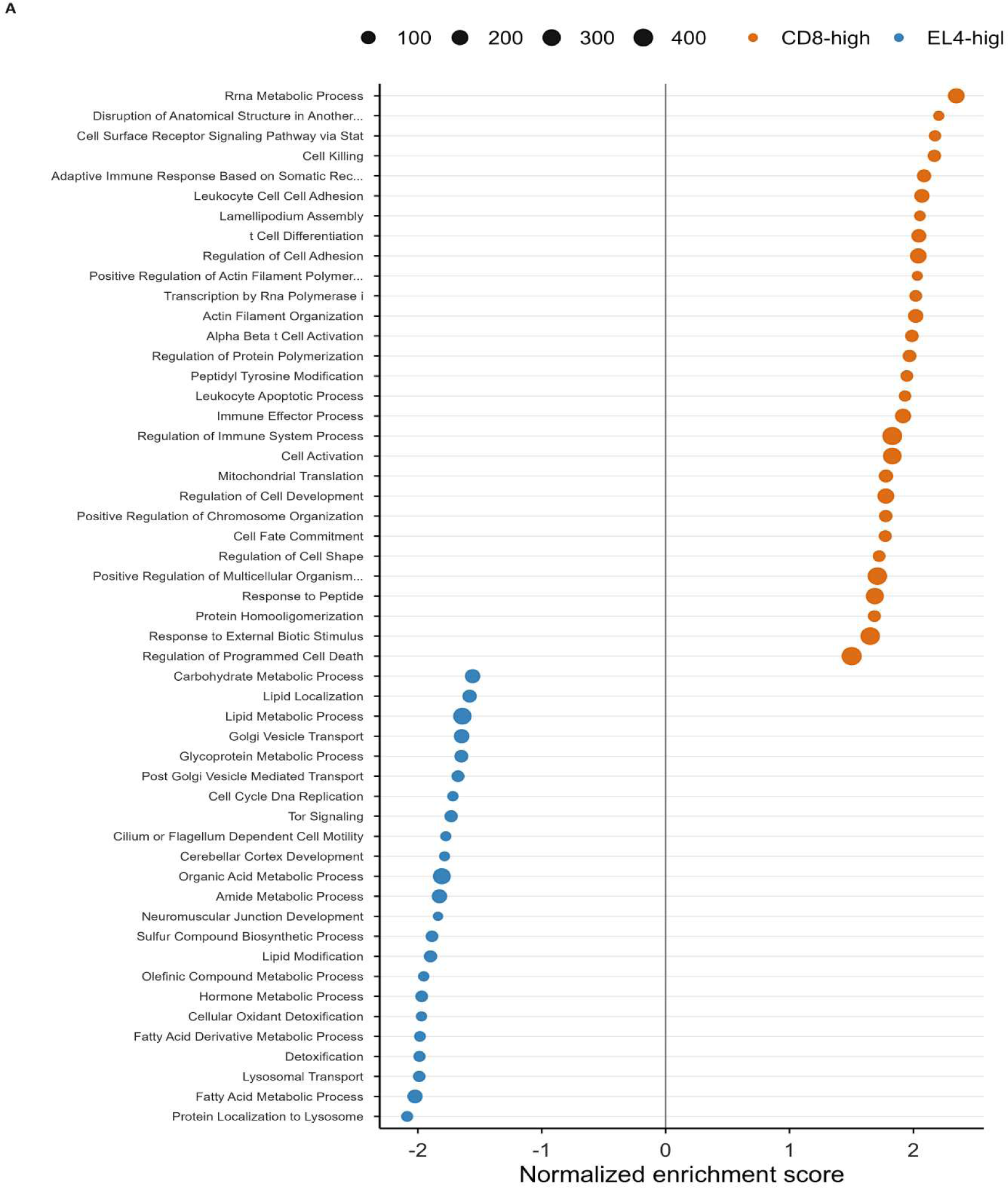
Nonredundant GO enrichment for the S phase proteome. All nonredundant GO Biological Process terms retained from enrichment of genes ranked by signed Student t statistics. Positive normalised enrichment scores indicate CD8⁺-higher enrichment, and negative scores indicate EL4-higher enrichment.

**Figure S4.**
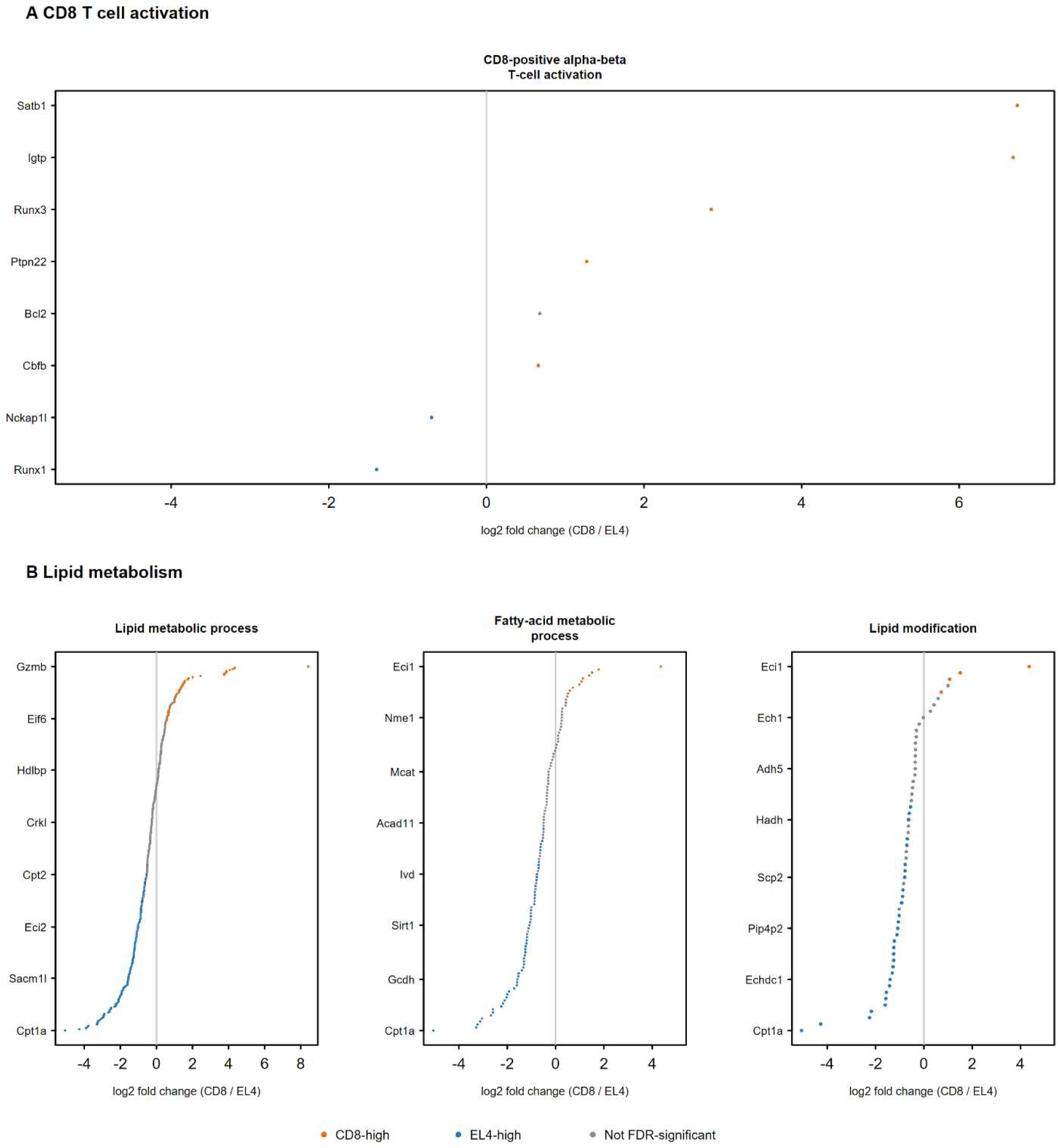
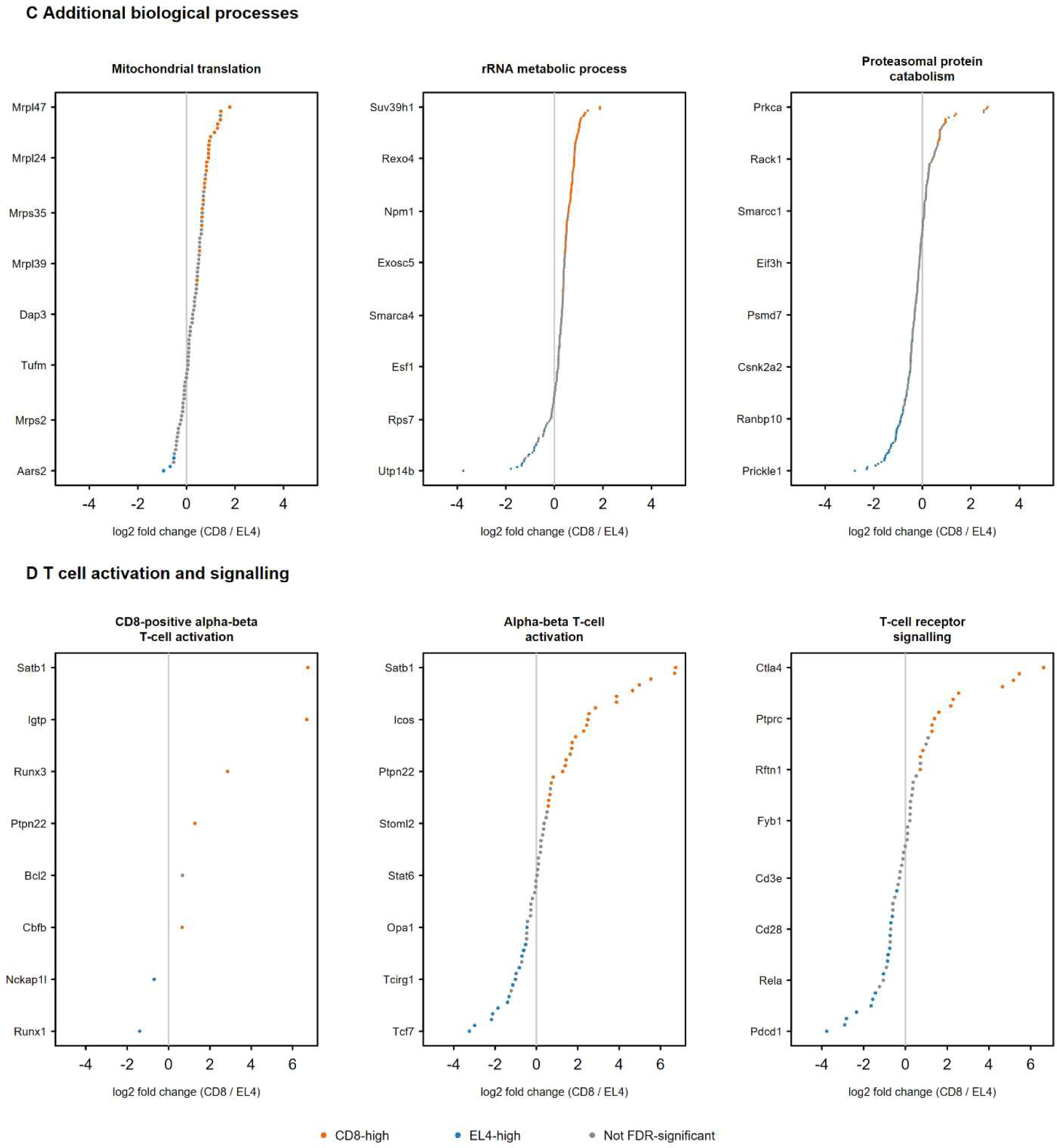
(pages 1–2). Measured proteins in selected official GO Biological Process terms. (A) All measured proteins assigned to the official GO term CD8-positive alpha-beta T cell activation. (B) All measured genes in selected official lipid-related GO terms. (C) All measured genes in selected additional GO terms retained as candidate supporting analyses. (D) All measured genes in selected official T-cell GO terms. Values are log₂ fold changes (CD8⁺/EL4). Colours indicate higher abundance in CD8⁺ or EL4 cells at the FDR threshold, or a difference below that threshold. Every measured gene is plotted and rows are ordered by fold change within each term. Selected gene names are labelled for readability. Table S1 contains all gene names and values.

**Figure S5.**
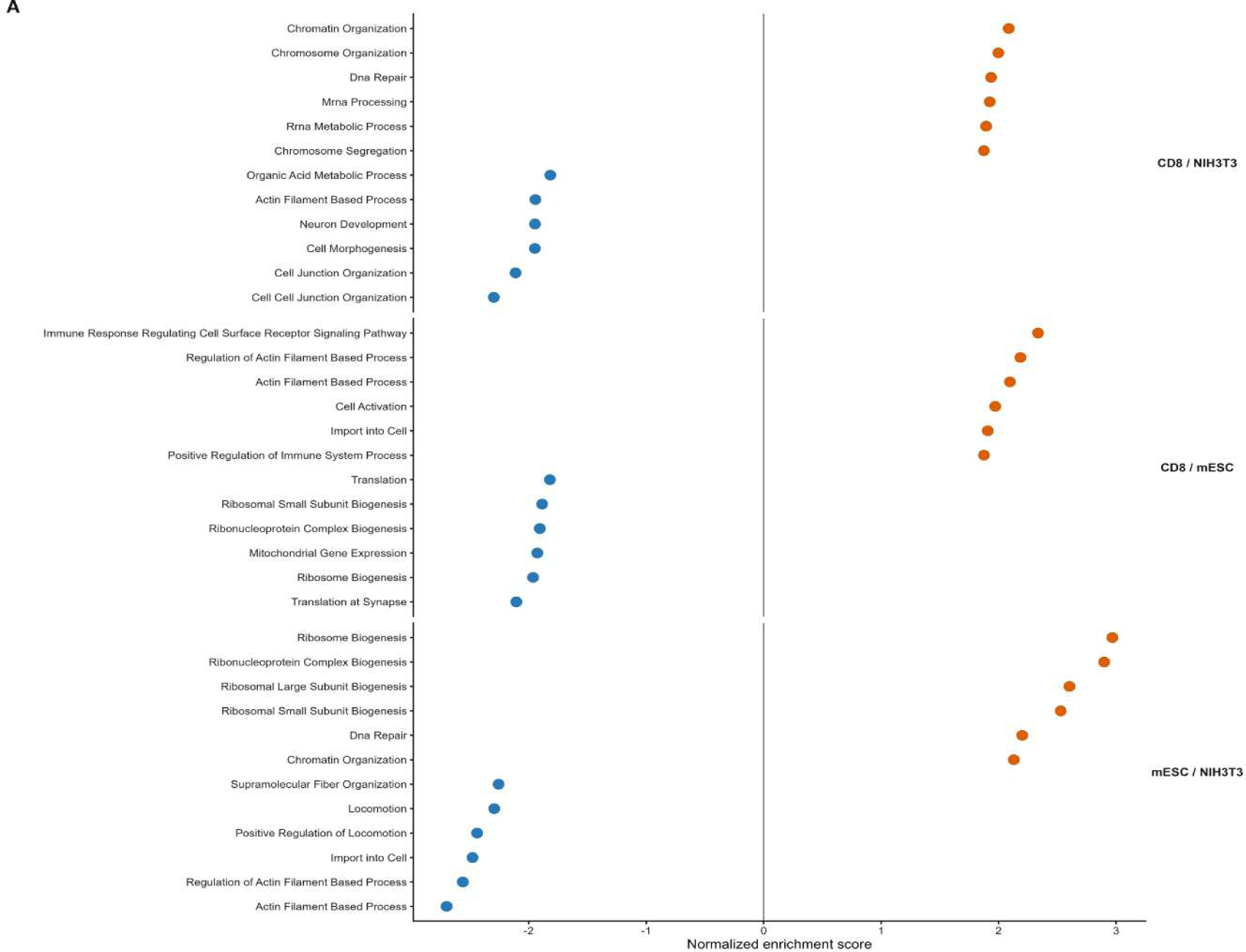
Reference-dependent proteomic signatures in the Lewis S phase dataset. Panels show nonredundant GO Biological Process terms from pairwise comparisons among CD8, mESC and NIH3T3 S phase samples in the published Lewis dataset. Terms passed Benjamini–Hochberg FDR < 0.05 after ranking genes by limma t statistics. Positive and negative normalised enrichment scores indicate enrichment in the numerator and denominator populations, respectively.

**Figure S6.**
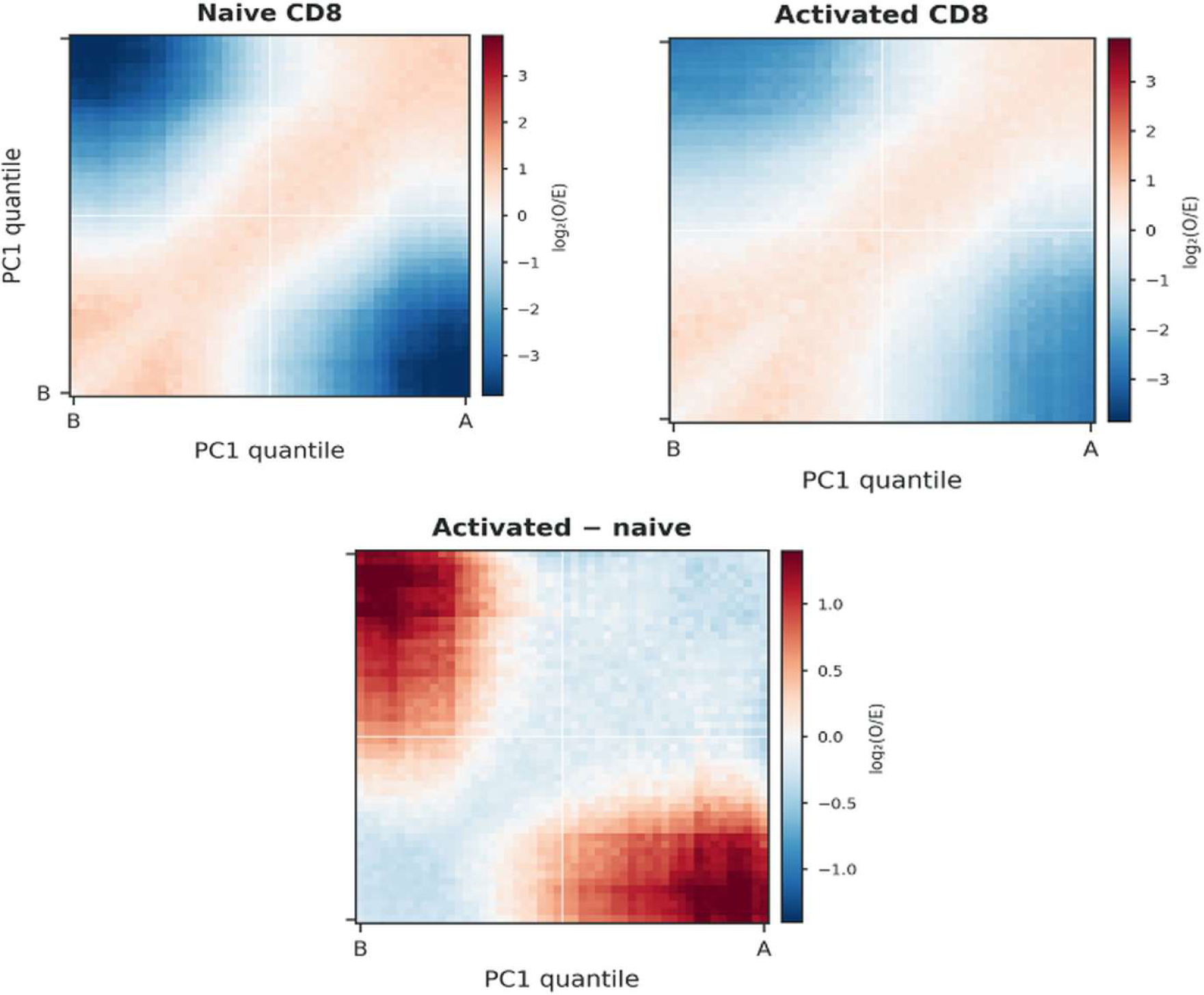
Hi-C compartment-segregation saddleplots. Published naive and activated CD8 Hi-C maps are shown on a shared B-to-A PC1-quantile axis together with the activated-minus-naive difference. The established segregation score decreased from 1.548 in naive CD8 cells to 1.063 after activation (activated minus naive = −0.485). Paired chromosome-bootstrap 95% CI, −0.530 to −0.434; empirical two-sided P = 0.002 from 1,000 resamples.

